# Human vagus nerve stimulation locked to sleep slow oscillations improves memory

**DOI:** 10.64898/2026.11.25.769271

**Authors:** Lisa Bastian, Tim Näher, Hong-Viet V. Ngo-Dehning, Emily Rusmich, Nils B. Kroemer, Sara D. Mednick, Pascal Fries, Jan Born

## Abstract

Sleep consolidates memories through the precise nesting of thalamocortical spindles in neocortical slow oscillations (SOs), a scaffold shaped by locus coeruleus (LC) noradrenaline, with the LC accessible via the vagus nerve. Yet, targeted non-invasive vagus nerve stimulation has been applied only to the waking human brain. Here twenty-six participants took three 90-min naps with online SO detection, and during the two test naps, after each detected SO, we applied a 0.5-s train of transcutaneous auricular vagus nerve stimulation (taVNS) spanning the SO up-state, delivered to the vagally innervated cymba conchae or a non-vagal control site. taVNS increased global SO up-state amplitude by 16.2 % and reduced co-occurring spindle amplitudes by 7.9 %, most strongly over right centroparietal cortex. Importantly, taVNS improved recognition-memory retention after sleep. Participants with the smallest spindles after taVNS exhibiting the best retention. Thus, closed-loop taVNS, likely through precisely timed LC noradrenaline release, improves memory retention independent of spindle enhancement.

## Introduction

The vagus nerve is the principal route by which the body’s internal state informs the brain. Most of its fibers are afferent, terminating in the nucleus of the solitary tract (NTS), which projects to the locus coeruleus (LC), the brain’s main source of noradrenaline, and onward to the amygdala, hippocampus and widespread neocortex.^1^ Stimulating vagal afferents raises LC firing rates and noradrenaline concentrations in precisely those regions that support memory formation.^2,3^ Engaging this pathway enhances memory, and the most promising time to do so appears to be during consolidation. In rodents, vagus nerve stimulation (VNS) delivered immediately after learning improved 24-h retention,^4,5^ and the same post-learning logic holds in humans: in patients with implanted stimulators, VNS given after learning enhanced retention without affecting learning itself.^6,7^

The pathway is now also accessible without surgery, as the auricular branch of the vagus nerve innervates the cymba conchae of the outer ear, and transcutaneous stimulation at this site (i.e. taVNS) leads to fMRI BOLD responses in the NTS and LC, whereas stimulation of non-vagally innervated parts of the pinna does not.^8,9^ Accordingly, taVNS has been reported to improve associative, emotional, episodic and short-term memory,^10–13^ though other studies found no overall benefit except for an improvement that was confined to recollection-based or emotionally arousing material,^12,14–16^ and further well-powered studies reported null findings.^17,18^ One plausible source of this heterogeneity is that these studies applied stimulation during wakefulness,^1^ whereas declarative memory is thought to be consolidated most effectively during particular sleep states.

Newly encoded hippocampal traces are repeatedly reactivated during non-rapid eye-movement (NonREM) sleep, gradually redistributing the representations toward neocortical networks.^19,20^ The temporal scaffold for this transformation is set by two NonREM rhythms and their nesting: the neocortical slow oscillation (SO), whose depolarizing up-state opens a global window of excitability,^21,22^ and thalamocortical spindles, which cluster in that up-state^23,24^ and relay hippocampal ripple-borne reactivation to the cortex^25–27^ (for reviews, see^28,29^). The precision of SO–spindle coupling predicts overnight retention and, in humans, clocks the endogenous reactivation of learned material.^30,31^ Critically, this scaffold can be modulated causally: auditory clicks in phase with ongoing SO up-states amplify SO events, boost phase-coupled spindle activity and improve declarative memory retention, whereas identical clicks delivered out of phase do not.^32^ Closed-loop stimulation, in other words, turns brain state from a nuisance variable into an experimental one.^33^

For a vagal intervention, this matters for a specific reason: LC neurons fire phase-locked to the cortical SO, discharging preferentially along its ascending flank, that is at the down-to-up state transition, where noradrenergic input is positioned to increase cortical excitability and promote plasticity.^34^ At the same time, noradrenaline is known to depolarize reticular thalamic and thalamocortical neurons thereby abolishing spindle oscillations.^35^ Continuous optogenetic LC activation during post-learning sleep reduces spindle occurrence as well as ripple–spindle coupling, and impairs memory consolidation.^36^ Thus, noradrenaline appears to have opposite effects on SOs and spindle events, which jointly support consolidation: It transiently increases the depolarized SO up-state^37^ while attenuating spindles.^33^ An intervention that raises LC noradrenaline release specifically during the SO up-state should thus drive these two markers in opposite directions.

Here we tested this using taVNS in young healthy adults who slept for 90 min in the afternoon on three occasions, while SOs were detected in real time from frontal EEG. On the two test days, each detected SO triggered a 0.5-s train of taVNS spanning the down-to-up transition and up-state, delivered either to the vagally innervated cymba conchae (Active) or to the scapha, which lacks vagal innervation (Sham). Active taVNS resulted in SOs with a larger positive up-state peak, whereas the corresponding spindles were reduced in amplitude, mainly over right centroparietal cortex. Importantly, Active versus Sham stimulation led to improved recognition-memory retention after sleep. This effect was related to spindle activity within the Active condition: Participants, in which Active stimulation was followed by the smallest spindles, showed the best recognition-memory retention.

## Results

Twenty-six healthy young adults (age: 24.20 ± 2.63 years, mean ± SD; range 20-29, 16 female) were tested in a within-subject design, attending a Baseline session and two test sessions (**Fig. 1A**). During the Baseline session, each participant took a 90-min midday nap equipped with polysomnography during which NonREM SOs were detected in real-time using an established algorithm.^32^ In the following test sessions that were at least two weeks apart, participants again napped for 90 min. During these naps, 0.5 s transcutaneous stimulation pulse trains (i.e. 50 pulses at 100 Hz) were administered during the down-to-up transition and up-state peak of the detected SOs to the left ear: either at the cymba conchae, which is innervated by the vagus nerve (Active condition), or at the scapha, which is not innervated by the vagus nerve (Sham condition; **Fig. 1B**). In both test sessions, episodic memory was assessed with a previously validated image-verb association task.^30^ Prior to the nap, participants learned associations between images of scenes or objects and verbs. For memory assessment, participants were prompted with one of the verbs and first asked to perform a word-recognition judgment (old or new) and then, for recognized words only, were asked to recall the associated image (**Fig. 1A**). Half of the verbs were prompted before the nap, and the other half after the nap.

**Figure 1.**
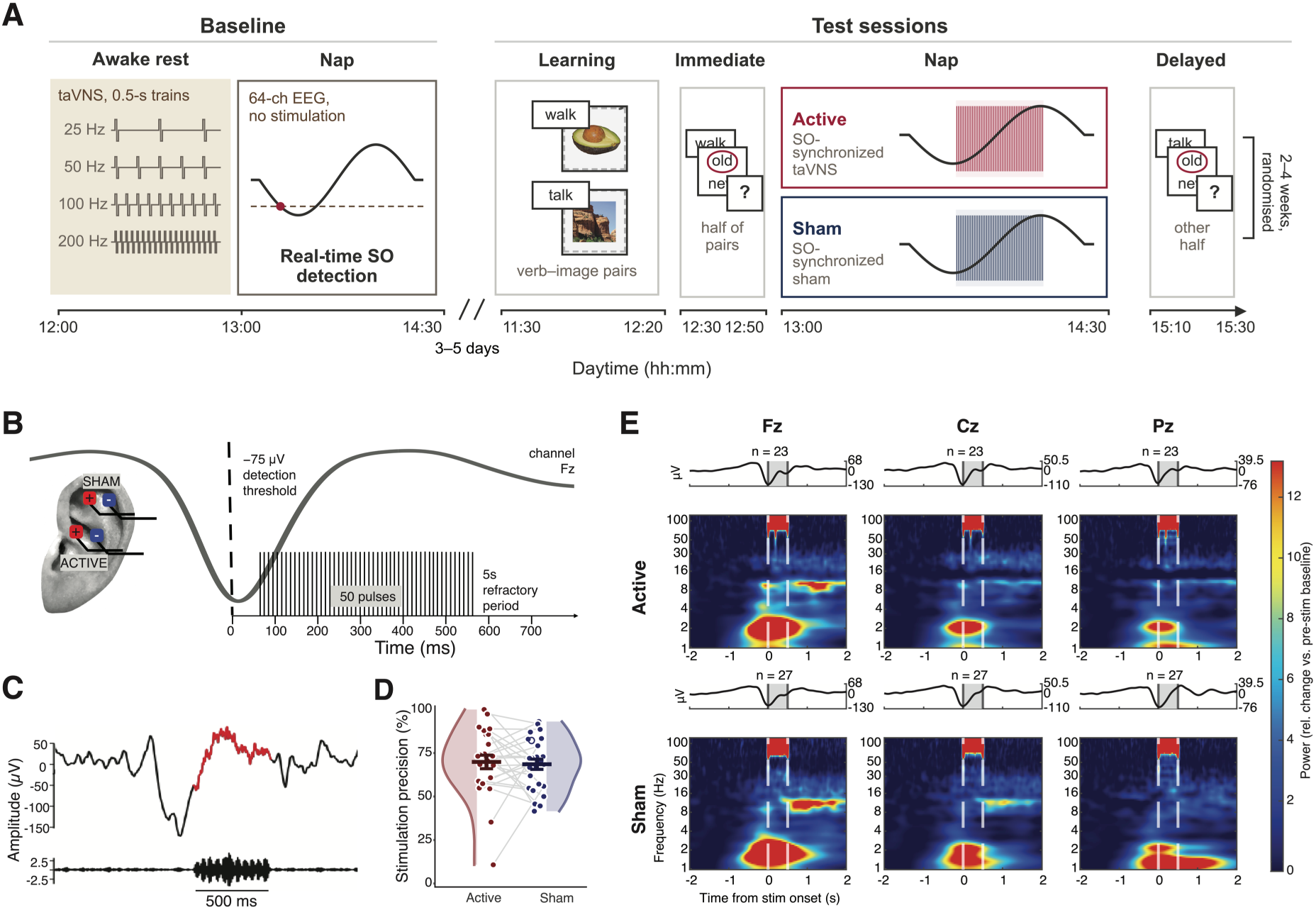
Experimental design, stimulation protocol and stimulation dynamics. (A) Within-participant crossover design. Baseline session: Active transcutaneous auricular vagus nerve stimulation (taVNS) at the cymba conchae and Sham stimulation at the scapha with 0.5-s pulse trains during awake rest at four different stimulation frequencies (wake control, 12:00-13:00) followed by a ∼90-min afternoon nap (13:00–14:30) with 64-channel polysomnography and real-time slow-oscillation (SO) detection, without stimulation. Test sessions: participants completed two test sessions on different days (minimally 3 days after the Baseline session, and minimally 2 weeks apart from each other), with either Active taVNS stimulation or Sham stimulation, in randomized order. Each comprised learning of image–verb associations (objects or scenes; 11:30–12:20), a Tetris distractor (12:20– 12:30), immediate retrieval of half the pairs (12:30–12:50) including old/new verb recognition, followed, for recognized verbs, by cued recall of the paired image. Then, participants took a 90-min nap with SO-synchronized Active taVNS or Sham stimulation (13:00–14:30), and delayed retrieval of the remaining pairs (15:10–15:30). (B) Stimulation protocol. Left ear with the two bipolar electrode pairs (+, anode; −, cathode): Active at the vagally innervated cymba conchae, Sham at the scapha. Each time the online algorithm detected an SO down-state crossing −75 µV at Fz, a 0.5-s train of 50 biphasic pulses (100 Hz, 300-µs pulse width, intensity below the individual pain threshold) was delivered across the SO down-to-up transition and up-state peak, followed by a 5-s refractory period. (C) Example trial at Fz. Top, broadband EEG (0.3-35 Hz) with the 0.5-s stimulation window highlighted in red; bottom, the same segment high-pass filtered, showing the 100-Hz artifact. (D) Stimulation precision, the percentage of delivered stimulations falling on an offline-verified SO. One point per participant (Active, n = 25; Sham, n = 26); half-violins: kernel density; horizontal line: mean; vertical bar: SEM. Conditions did not differ (*t*_25.8_ = 0.35, two-sided *P* = .732, 95 % CI [−7.17, 10.08], *d* = 0.09). (E) Time–frequency power locked to the delivered pulse in one representative participant (1–120 Hz, relative change from a −2 to −1 s pre-stimulus baseline, linked-mastoid reference) at Fz, Cz and Pz, for Active (top, n = 23 trials) and Sham (bottom, n = 27 trials). Strips above each map show the SO average (filtered between 0.3-4 Hz); dashed lines and shading mark the 0.5-s train. The color scale is set to the power range of the sleep EEG outside that window; because the artifact is orders of magnitude larger, it exceeds the scale. Artifact is mostly present > 50 Hz.

First, we assessed the timing of the stimulation. Indeed, the stimulation pulse trains were precisely synchronized to the down-to-up state transition and the up-state of the SOs (**Fig. 1C**): across all stimulated SOs, the first pulse followed the SO trough over Fz, where SO troughs were detected, by a median of 42 ms in Active (interquartile range, IQR, −16 to 80 ms) and 40 ms in Sham (IQR −20 to 80 ms). Per-participant median latencies did not differ between conditions (Active 30.4 ± 9.73 ms, Sham 27.0 ± 6.81 ms, across participants; *b* = +5.8 ms, 95 % CI [−13.0, 24.6], *t*_19.9_ = 0.61, *P* = .551). SO hit rate for stimulated events was similar across Active vs. Sham conditions (+1.45 pp, 95 % CI [−7.17, 10.08], *t*_25.8_ = 0.35, *P* = .732, *d* = 0.09; **Fig. 1D**). Stimulation intensity was titrated individually for each site to a comparable perceived intensity, i.e. clearly perceptible but not painful (see Methods). Because stimulation at the cymba conchae is usually experienced as more intense than at the control site at the same current,^38^ matching perceived intensity was expected to require a somewhat higher current at the scapha. Accordingly, current intensity was descriptively higher for Sham than for Active, although this difference did not reach significance (*b* = 0.23 mA; 95 % CI [−0.002, 0.45]; *t*_23.0_ = 2.05, *P* = .052, *d* = 0.53). The number of stimulations did not differ between conditions (*b* = 18.96, 95 % CI [−19.32, 57.24], *t*_23.9_ = 1.02, *P* = .317, *d* = 0.25).

Although the stimulation frequency at 100 Hz was markedly higher than our frequency bands of interest (i.e. SOs at ∼0.3-1.25 Hz and spindles at ∼12-16 Hz), frequency smearing of the stimulation artifact was expected. **Figure 1E** shows average time-frequency spectra for one participant around stimulation onset over Fz, Cz and Pz. The stimulation artifact dominated frequencies above ∼55 Hz (see **Fig. S1**). However, time–frequency power did not differ between conditions within 2 s after stimulation onset (2D cluster-based permutation test across the time–frequency window between 0–2 s and 1–120 Hz; all cluster *P* ≥ .79; **Fig. S1**). Sleep macroarchitecture differed across the three naps (**Table S1**). After FDR correction across the sleep measures (applied separately to the six duration measures in minutes and the five percentage measures; see Table S1), the conditions differed in REM sleep, both in absolute duration (Baseline 5.6 ± 6.7 min, Active 9.1 ± 9.6 min, Sham 11.0 ± 9.5 min; *F*_2,49.3_ = 6.04, *P*_FDR_ = .027) and as a proportion of the sleep period (6.7 ± 8.0 %, 10.4 ± 10.1 % and 12.2 ± 10.5 %; *F*_2,49.3_ = 5.00, *P*_FDR_ = .048), and in the proportion of N3 sleep (Baseline 23.1 ± 17.1 %, Active 17.1 ± 14.8 %, Sham 12.2 ± 11.6 %; *F*_2,48.8_ = 4.28, *P*_FDR_ = .048). Active and Sham, the comparison of interest, did not differ significantly in any of these measures (REM duration *P* = .228; REM-% *P* = .303; N3 *P* = .216). The differences instead involved the Baseline nap, which was always the first session: participants obtained less REM sleep during Baseline than during Sham (*P* = .001 for minutes, *P* = .003 for percent) or Active (*P* = .035 and *P* = .048), and a higher proportion of N3 sleep during Baseline than during Sham (*P* = .005), but not significantly so compared with Active (*P* = .109). The differences in sleep architecture are therefore best may be attributed to first-night effects for the Baseline session, rather than vagal stimulation.

### NonREM broadband, slow wave and sigma power are comparable across conditions

Before investigating the stimulation-locked EEG dynamics in detail, we compared the overall NonREM power spectra excluding stimulation windows of 0.6 s (the 0.5 s window of actual stimulation ±0.05 s on both sides). Because stimulation windows were masked in all three conditions, including Baseline, the spectra describe the background NonREM EEG rather than the response to the pulse. The grand-average NonREM power spectra of the three conditions were indistinguishable across the whole 0.5–30 Hz range (**Fig. 2A**; smallest cluster *P* = .131 for Sham−Baseline at 13.5–14.8 Hz; largest single-bin *t* = 2.82). The same held for the two frequency bands of interest: in linear mixed models on channel-averaged log10 band power, neither slow-wave (0.5–4 Hz; *F*_2,43.3_ = 0.18, *P* = .835) nor sigma power (12–16 Hz; *F*_2,39.2_ = 1.81, *P* = .178) differed between conditions.

**Figure 2.**
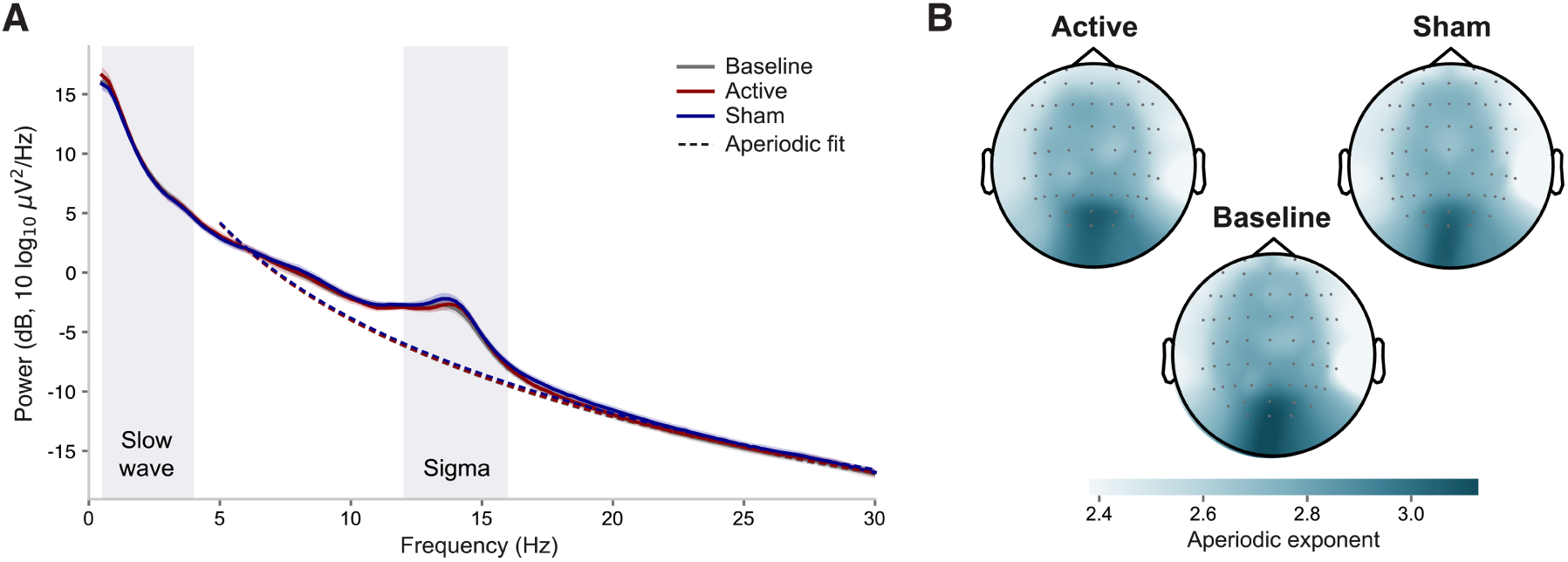
NonREM power spectra and the aperiodic component across conditions. (A) Grand-average NonREM power spectrum for the stimulation-free Baseline nap (Baseline, n = 24), Active (n = 21) and Sham (n = 22) stimulation, averaged over all 58 scalp channels and over participants; shading, SEM across participants. Spectra were computed with Welch’s method on 4-s Hanning-tapered segments (50 % overlap) tiled across each continuous stretch of N2/N3 sleep. Any segment overlapping a stimulation window (0.6 s; in Baseline, the time at which a pulse would have been delivered) was discarded as a whole, so no segment contained excised data. Dashed lines, aperiodic (1/f) component fitted with specparam over 5–30 Hz. Shaded bands mark the slow-wave (0.5– 4 Hz) and sigma (12–16 Hz) ranges used for the band analyses. Each frequency bin was modeled as power ∼ condition + (1 | participant), and significance testing was corrected for the multiple comparisons across frequencies by a cluster-based permutation test with 5,000 within-participant label permutations; no cluster survived in any contrast (smallest cluster *P* = .131). Neither slow wave (*F*_2,43.3_ = 0.18, *P* = .835) nor sigma power (*F*_2,39.2_ = 1.81, *P* = .178) differed between conditions. (B) Aperiodic exponent per channel, one topography per condition on a common color scale. The aperiodic exponent was modeled as value ∼ condition + (1 | participant), with two-sided pairwise contrasts, and did not differ between conditions (*F*_2,40.3_ = 1.08, *P* = .348)

We also asked whether the stimulation changed the aperiodic, scale-free component of the spectrum, which is considered to reflect the network balance of excitation and inhibition^39^ and could shift broadband power without shifting any single band. We fitted the aperiodic component with specparam (see Methods for details) across 5–30 Hz only, to exclude slow wave frequency peaks that would inflate the slope (**Fig. 2A**). As expected for NonREM sleep, the aperiodic component was steep, (Baseline 2.71, Active 2.70, Sham 2.67; median fit r² = 0.997); the aperiodic component did not differ between conditions (*F*_2,40.3_ = 1.08, *P* = .348; **Fig. 2B**). Together, this indicates that any effect of taVNS reported below is not carried by a global change in NonREM power, in either the oscillatory or the aperiodic component, and is instead confined to the stimulation-locked events.

### taVNS increases SO up-states compared to Baseline

Given the relevance of spindles and SOs for memory consolidation, one of our main questions was how taVNS affects the SO and coinciding spindle morphology. The positive peak potential of the stimulated SOs was higher in the Active than Baseline condition by a median of +8.8 µV across all 58 channels, or 16.2 % (significant at 38 of 58 channels after FDR correction; smallest *P* = .0019 at TP8, *q* = .035, **Fig. 3A left**). The corresponding Active−Sham contrast followed a similar pattern but did not survive FDR correction (median difference +7.1 µV, smallest *P* = .0060 at PO7, *q* = .162, **Fig. 3A middle**). The Sham−Baseline difference was small and did not reach significance at any channel (median difference +2.2 µV, smallest *P* = .176, **Fig. 3A right**). As expected, the preceding SO trough was unchanged, with an Active−Baseline median difference of −0.03 µV and an Active−Sham median difference of −2.2 µV, with no channel surviving FDR correction in either contrast. Accordingly, the trough-to-peak amplitude increased by a similar amount as the up-state: a median of +9.6 µV for Active−Baseline and +8.8 µV for Active−Sham. Neither contrast survived FDR correction (smallest *P* = .0031 at PO8, *q* = .097, and *P* = .0070 at P5, *q* = .263, respectively), and Sham vs. Baseline did not differ (median −0.2 µV). The rise from the SO trough to the up-state was steeper under Active stimulation than at Baseline (+33.6 µV/s, 4 of 58 channels, smallest *P* = .0004 at P5, *q* = .014), and the Active−Sham difference in this slope was of similar size (+36.0 µV/s) but did not survive FDR correction (smallest *P* = .0042 at P5, *q* = .242); Sham and Baseline did not differ (−3.3 µV/s, no channel below *q* = .05).

**Figure 3.**
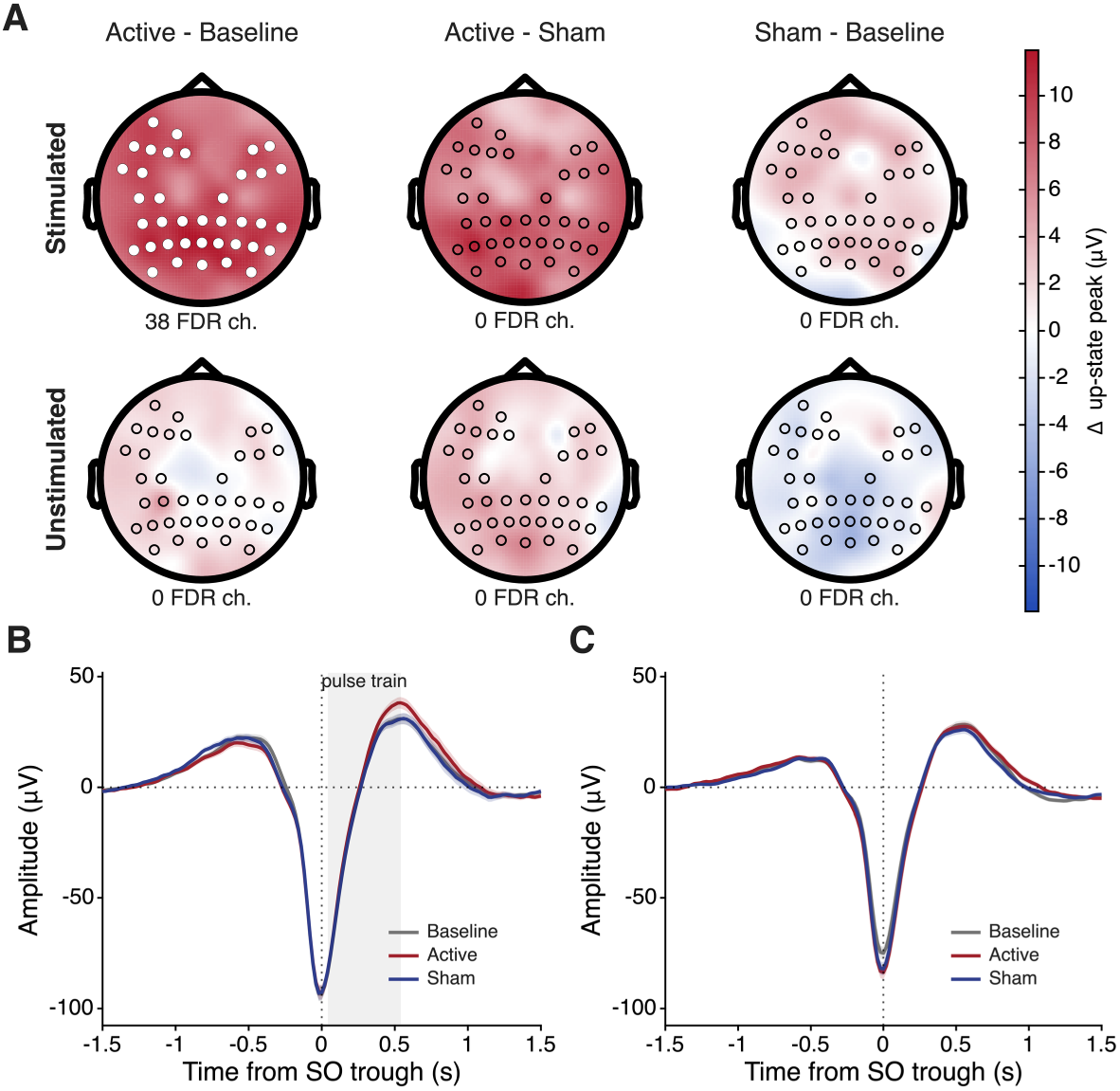
SO morphology for stimulated and unstimulated events. (A) Topographies of the between-condition difference in SO up-state (positive-peak) amplitude for stimulated (top) and unstimulated SOs (bottom). Color, model estimate in µV, on one scale for all maps; white dots, channels surviving Benjamini–Hochberg correction across the 58 channels (*q* < .05), counted below each map; black circles, the channels averaged in B and C. For stimulated SOs, Active−Baseline reached significance at 38 of 58 channels (median +8.8 µV; smallest *P* = .0019 at TP8, *q* = .035); Active−Sham (median +7.1 µV; smallest *P* = .0060 at PO7, *q* = .162) and Sham−Baseline (median +2.2 µV; smallest *P* = .176) at none. For unstimulated SOs, no channel survived correction in any contrast (smallest *P* = .052; median Active−Baseline +1.3 µV, Sham−Baseline −1.5 µV). (B) SO-trough-locked broadband EEG of stimulated SOs, averaged over the 38 channels at which Active−Baseline was significant in A (black circles in A) including all participants (26 participants; Baseline, n = 24; Active, n = 20; Sham, n = 22); shading, ± SE. Grey area, pulse train (median onset 42 ms after the SO trough; 500 ms). Epochs were corrected to a pre-SO baseline (−2 to −1 s). (C) As B, for unstimulated SOs from the same recordings, that is SOs detected outside any stimulation (26 participants; Baseline, n = 24; Active, n = 21; Sham, n = 22). The y-axis is shared with B. Because the channels in B and C were selected on the Active−Baseline effect in A, these panels illustrate the effect and were not used for inference.

The analyses were repeated as control in **Figure 3A (bottom row)** and **C** for unstimulated SOs; i.e. SOs from the same recording condition that were not stimulated and did not occur in the 5-s refractory periods after stimulation (see Methods for details). No channel survived correction in any contrast for the up-state (smallest *P* = .052), and the median differences were an order of magnitude smaller (Active−Baseline +1.3 µV, Sham−Baseline −1.5 µV; **Fig. 3A, bottom row**). Because these events come from the same naps, the same participants and the same detector, a difference arising from recording-level factors, like impedance, electrode placement, overall sleep depth, would be expected to appear here as well. The waveforms in **Fig. 3B** and **C** are shown for illustration only, because the channels contributing to the average waveforms were selected based on the Active−Baseline effect.

Importantly, the up-state difference for stimulated SOs did not scale with delivered current. Across participants, the Active−Baseline difference was unrelated to Active current intensity (Spearman ρ = +0.12, *P* = .64, n = 19), and the Sham−Baseline difference was unrelated to Sham intensity (ρ = +0.02, *P* = .92). Because current intensity was titrated separately per stimulation site and differed between Active and Sham in 16 participants, the within-participant test is informative: the Active−Sham difference in up-state amplitude was unrelated to the Active−Sham difference in current intensity (ρ = −0.04, *P* = .88, n = 16). Furthermore, Sham used higher mean current than Active (1.23 ± 0.43 vs 0.98 ± 0.44 mA) while producing the smaller up-state difference, the opposite of what would be predicted by a spurious effect of the physical stimulation intensity either in the form of a direct stimulation artifact or mediated by physiological responses. And the effect was unrelated to how many stimulations a participant received (ρ = +0.19, *P* = .42), or to how many stimulated SOs entered the average (ρ = +0.25, *P* = .29).

### taVNS robustly reduces spindle amplitude

For stimulated spindles, i.e., spindles co-occurring with a stimulated SO, we found that the maximum peak-to-trough amplitude was lower in the Active than Baseline condition, by a median of 1.60 µV across all 58 channels, or 7.9 % (significant at 16 of 58 channels spanning frontal, central and parietal regions; smallest *P* = .00005 at P4, *q* = .002; **Fig. 4A left, B**), and lower in Active than in Sham by a median of 1.44 µV (at 9 of 58 channels) over right centroparietal regions where fast spindles are most prominent (smallest *P* = .00001 at P4, *q* = .0003; **Fig. 4A middle, B**). The two clusters overlapped at channels P2, FC4, C4, CP4, P4 and CP6. Sham and Baseline did not differ at any channel (median −0.06 µV; **Fig. 4A right, B**). The maximum of the spindle envelope yielded very similar results (Active−Baseline 16/58 channels, −0.56 µV; Active−Sham 8/58 channels, −0.49 µV; Sham−Baseline 0/58 channels). The reduction did not depend on this channel selection. Averaged over all 58 channels, the spindle-band RMS amplitude of stimulated spindles was lower under Active than under Baseline (cluster-based permutation test over time, −1.06 to +0.86 s around the spindle trough, *P* = .001) and Sham (−0.28 to +0.96 s, *P* = .016), whereas Sham and Baseline did not differ (largest cluster *P* = .29; **Fig. 4C, D**). Likewise, the peak-to-trough amplitude averaged over all channels differed between conditions (*F*_2,37.8_ = 7.52, *P* = .0018; **Fig. 4E**): it was lower under Active than under Baseline (−2.04 µV, 95 % CI [−3.24, −0.84], *P* = .0014) and Sham (−2.16 µV, 95 % CI [−3.44, −0.87], *P* = .0016), whereas Sham and Baseline did not differ (+0.12 µV, *P* = .84).

**Figure 4.**
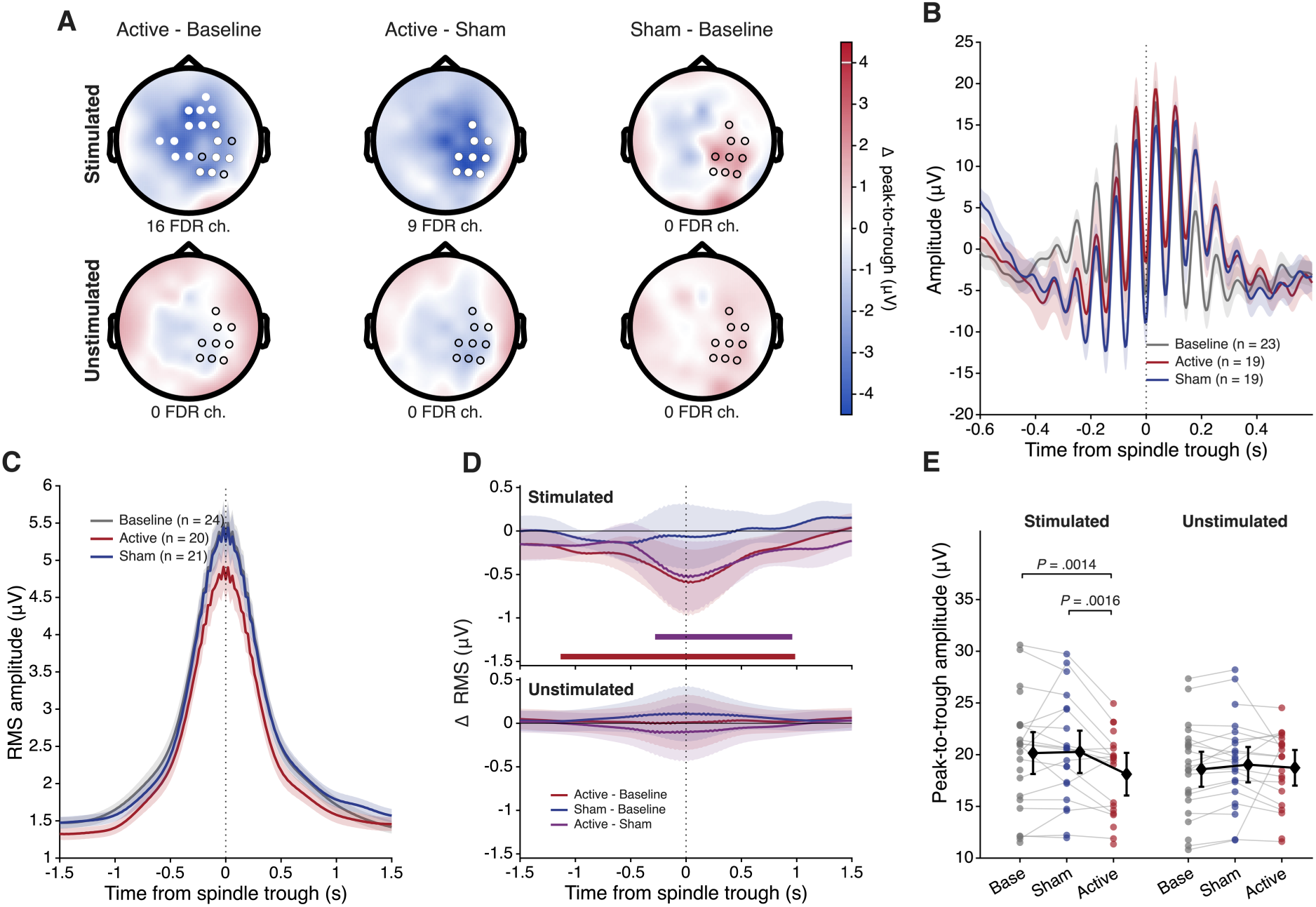
Spindle morphology for stimulated and unstimulated events. (A) Topographies of the between-condition difference in maximum peak-to-trough spindle amplitude for stimulated (top) and unstimulated spindles (bottom). Color, model estimate in µV, on one scale for all maps; white dots, channels surviving Benjamini–Hochberg correction across the 58 channels (*q* < .05), counted below each map; black circles, the channels averaged in B. For stimulated spindles, Active−Baseline was significant at 16 of 58 frontal, central and parietal channels (median −1.60 µV; smallest *P* = .00005 at P4, *q* = .002) and Active−Sham at 9 right centroparietal channels (median −1.44 µV; smallest *P* = .00001 at P4, *q* = .0003); the two overlapped at FC4, C4, CP4, CP6, P2 and P4. Sham−Baseline did not differ at any channel (median −0.06 µV). For unstimulated spindles, no channel survived correction in any contrast. (B) Trough-locked broadband (0.3–30 Hz) average of stimulated spindles over the nine right centroparietal channels at which Active−Sham was significant in A (black circles in A; Baseline, n = 23; Active, n = 19; Sham, n = 19 participants). Lines, mean across participants; shading, SEM across participants. (C) Spindle-band root-mean-square (RMS) amplitude of stimulated spindles averaged over all 58 channels (no channel selection). Each participant’s EEG was band-pass filtered around the individual fast-spindle peak frequency (± 1 Hz), and the RMS was computed in a moving 200-ms window. Lines, condition means estimated by the same mixed model as in A, fitted every 20 ms to the channel-averaged traces of all participants (26 participants; Baseline, n = 24; Active, n = 20; Sham, n = 21); shading, ± SE. (D) Model contrasts of the RMS amplitude over time for stimulated (top) and unstimulated spindles (bottom; 26 participants; Baseline, n = 24; Active, n = 21; Sham, n = 22). Lines, estimates of Active−Baseline, Sham−Baseline and Active−Sham; shading, 95 % CI. Both rows share the y-axis. Horizontal bars, clusters with *P* < .05 (cluster-based permutation test over time, 5,000 permutations),. (E) Peak-to-trough amplitude averaged over all 58 channels, for each participant and nap, stimulated (left) and unstimulated spindles (right). Grey lines join the naps of one participant (a missing nap leaves a gap); black diamonds, model-estimated condition means ± 95 % CI. Brackets, *P* values of the pairwise model contrasts; above, the omnibus test of condition (Satterthwaite degrees of freedom).

This reduction was specific to stimulated spindles. For unstimulated spindles from the same recording condition, no channel survived correction in any contrast, neither for the amplitude nor for the envelope maximum (**Fig. 4A, bottom row**), and averaged over all channels neither the RMS amplitude (no time point exceeded the cluster-forming threshold; **Fig. 4D, bottom**) nor the peak-to-trough amplitude differed (*F*_2,39.6_ = 0.36, *P* = .70; **Fig. 4E**). Since these events come from the same naps, participants and detector, a difference driven by recording-level factors would be expected to appear here as well. We did not compare stimulated and unstimulated events directly because stimulated spindles are by far rarer than unstimulated ones: the median channel contributed 16 stimulated spindles (IQR 10–24) against several hundred unstimulated ones. However, our effect was unrelated to how many spindles entered the average (ρ = −0.04 for Active, +0.31 for Sham, −0.38 for the difference; all *P* > .20).

The taVNS-specific spindle amplitude reduction is likely not caused by a stimulation artifact, because Sham delivered higher mean current than Active stimulation, but showed no difference from Baseline. In fact, the effect was unrelated to delivered current, both across participants (ρ = −0.12, *P* = .690) and within participants, using the Active−Sham current intensity difference (ρ = +0.11, *P* = .727). Furthermore, spindle onsets were not locked to the stimulation (see **Fig. S2**). Across events, the stimulation pulse train began 43 % of the way through the spindle in Active and 39 % in Sham (median), that is shortly before its midpoint, with a wide spread (IQR 16–74 % in Active and 16–70 % in Sham). Expressed as latency, the spindle had already been running for a median of 295 ms (Active) and 287 ms (Sham) when the pulse train began. The two overlapped for a median of 397 ms (Active) and 415 ms (Sham), that is 79 % and 83 % of the 500 ms pulse train and roughly 46 % and 45 % of the spindle (expressed as median of per-event fractions, i.e. the pulse train either extended beyond the end of the spindle or ended before it). The pulse train lay entirely inside the spindle in 37.6 % of Active and 41.4 % of Sham events. None of these parameters differed between the stimulation conditions (all *P* ≥ .26). Thus, the evidence points to a physiological effect rather than a stimulation artifact.

It is possible that the observed spindle suppression may leave the thalamocortical network less refractory leading to more spindles in the interval that follows. Thus, we also examined the post-stimulation interval, that is, spindles beginning within the 5-s inter-stimulus interval without containing a stimulation onset. Expressed per stimulation, post-stimulation spindle rate over the nine-channel cluster of **Fig. 4A** was equivalent across conditions (Active 0.73, Sham 0.73, Baseline 0.74 spindles per stimulation; Active−Sham *b* = +0.047, SE = 0.064, *P* = .46, 43 cells from 25 participants). Nor were post-stimulation spindles reduced in amplitude (see **Table S2**). Over the same cluster the Active–Sham difference was −0.93 µV, roughly a quarter of the −3.47 µV Active−Sham difference for stimulated spindles on the same nine channels, and no channel survived FDR correction anywhere on the scalp (smallest *P* = .0016 at CP6, *q* = .091); the same held for the envelope maximum, and for duration and frequency (all *q* > .09). Accordingly, the post-stimulation interval was in this respect also indistinguishable from the respective interval following unstimulated spindles. The corresponding cluster difference was −1.04 µV, which likewise did not exceed FDR-corrected significance thresholds at any channel (smallest *P* = .031 at P4). Based on the spindle refractoriness,^40,41^ participants whose stimulated spindles were most reduced are expected to display the highest rebound in spindle rate during the post-stimulation interval. But they did not: under Active stimulation the two were unrelated, and if anything, positively rather than negatively associated (Spearman ρ = +0.06, *P* = .80; Sham ρ = +0.28, *P* = .25).

### Lower spindle amplitude is associated with better memory

In a previous study, SO-synchronized auditory stimulation enhanced SO amplitude and memory formation during sleep.^32^ We tested whether SO-synchronized taVNS had similar effects, and if so, whether the taVNS-specific reduction in spindle amplitudes were associated with it.

Before the nap, memory performance was well-matched across conditions. Verb recognition (Active: d’ = 1.73; Sham: d’ = 1.908; *b* = −0.172, SE = 0.139, *P* = .217) as well as cued image recall (Active: 52.1 %, Sham: 53.9 %; *b* = −0.022, SE = 0.031, *P* = .480) did not differ between Active and Sham conditions. However, considering the change in memory performance from before to after the nap including the stimulation intervention, we found a significant difference: Verb recognition memory declined by about a quarter of a d′ unit less under Active (Δd’ = −0.475) compared to Sham stimulation (Δd’ = −0.734; *b =* 0.258, SE = 0.128, *P* = .044, **Fig. 5A**). Recall of the associated image, on average, also deteriorated less during Active than Sham stimulation, however, without reaching statistical significance (Active: −10.3 %, Sham: −11.6 %; *b* = 0.013, SE = 0.031, *P* = .683, **Fig. 5B**).

**Figure 5.**
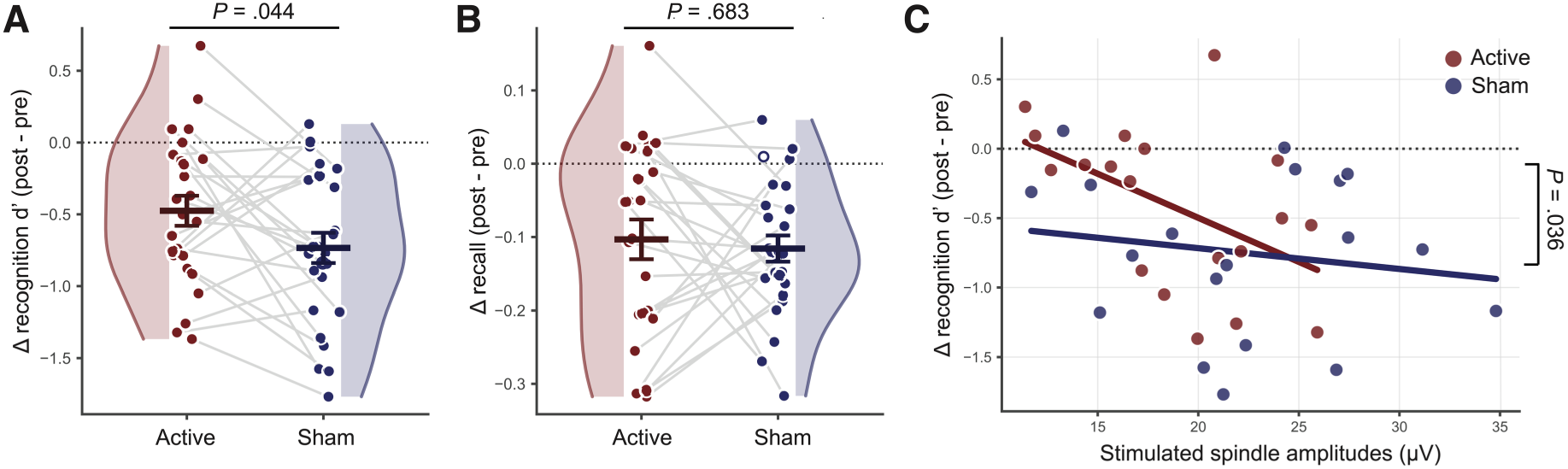
Memory performance and its association with spindle amplitude. (A-B) Change across the nap (post- minus pre-sleep) in recognition d′ (A) and in cued recall, expressed as correctly recalled images per recognized verb (B). One point per participant and condition; gray lines join the two sessions of a participant; filled markers, participants contributing both conditions; open markers, participants contributing one. Half-violins show the kernel density; horizontal bar, mean; whiskers, SEM. Data from all 26 participants were included (Active, n = 25; Sham, n = 26). The retention of recognition memory was improved after Active compared to Sham stimulation (*b* = +0.257, *P* = .044), whereas cued recall did not differ (*b* = +0.013, *P* = .683). (C) Change in recognition d′ against the mean peak-to-trough amplitude of stimulated spindles over the nine-channel centroparietal cluster of Fig. 4A, one point per participant and condition (38 sessions from 25 participants; Active, n = 19; Sham, n = 19). Lines, least-squares fits per stimulation condition. The Condition x Amplitude interaction was significant (*b* = −0.060, *z* = −2.09, two-sided *P* = .036): smaller stimulated spindles accompanied less forgetting under Active stimulation (Spearman ρ = −0.525, *P* = .021) but not under Sham (ρ = −0.058, *P* = .814).

Recognition memory was not associated with SO peak amplitude (stimulated SO up-state, averaged over all 58 channels; Active: ρ = −0.05, *P* = .821, n = 20; Sham: ρ = −0.13, *P* = .573, n = 22; Condition × Amplitude: *b* = +0.013, SE = 0.012, *z* = 1.10, *P* = .273). Interestingly, however, recognition memory was significantly associated with spindle amplitudes, and this effect was specific to the Active taVNS condition (Condition x Amplitude: *b* = −0.060, SE = 0.029, *z* = −2.09, *P* = .036; **Fig. 5C**). Under Active stimulation only, smaller stimulated spindles were correlated with less forgetting (ρ = −0.525, *P* = .021). For Sham stimulation, recognition memory did not correlate with spindle amplitude (ρ = −0.058, *P* = .814). The direction is coherent with the reported spindle result itself, where Active taVNS reduced these amplitudes. Within this Active condition, lower amplitude accompanies better retention.

### taVNS attenuates SO-induced increases in heart rate compared to Sham

Vagal stimulation does not only affect the brain but has also efferent peripheral effects,^42–44^ and SOs have been shown to be accompanied by a transient acceleration of heart rate^45^ that peaks roughly 2–4 s after the SO.^46^ Thus, in an exploratory analysis, we investigated RR intervals time-locked to stimulation pulse-train onset during the SO cycle. We found RR acceleration in all three conditions, including Baseline naps, on which SOs were detected online but no stimulation was delivered (**Fig. 6A**). Active stimulation had a blunting effect on this SO-related RR acceleration relative to Sham condition between +2.50 and +4.25 s after pulse-train onset (mean difference +1.62 % of pre-stimulus RR, *P* = .033, cluster-based permutation test, 5,000 permutations; **Fig. 6A**), approximately halving its peak (−1.66 % under Active against −3.17 % under Sham). Sham and Baseline did not differ at any latency, and no cluster formed before stimulation onset. An analysis in a beat-indexed frame confirmed these results (Supplementary Results; **Fig. S3A**). Additionally, we explored tonic autonomic balance across the nap, indexed by high- and low-frequency heart rate variability, and found that neither metric individually nor their ratio differed between stimulation conditions (Supplementary Results; **Fig. S4**).

**Figure 6.**
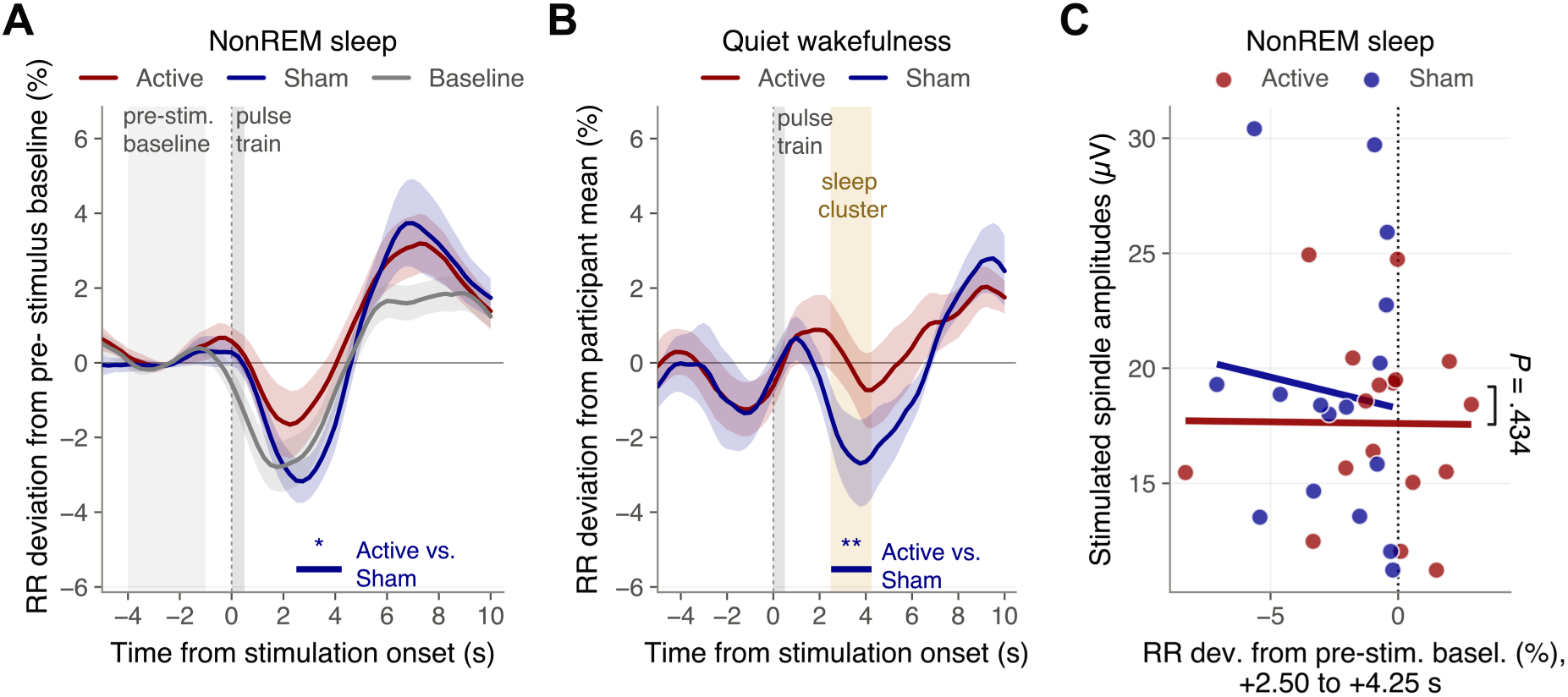
The heart rate response locked to the stimulation during NonREM sleep and quiet wakefulness, and its relation to spindle amplitude. (A) RR interval as percentage deviation from a pre-stimulus baseline, time-locked to the onset of the 500 ms stimulation pulse train. Positive values indicate a longer RR interval, i.e. a slower heart rate; pre-stimulus baseline −4 to −1 s (light gray band); the pulse train is the dark gray band at *t* = 0. Curves and ribbons are means ± SEM across participants. Active, n = 17; Sham, n = 16; Baseline, n = 21 participants (25 in total). The horizontal bar marks the significant Active versus Sham cluster (+2.50 to +4.25 s, *P* = .033); Active versus Baseline did not reach significance (+6.00 to +7.50 s, *P* = .054), and Sham and Baseline did not differ at any latency. Statistics are linear mixed-effects models fitted at each lag, with cluster-based permutation over the lag axis (5,000 permutations) restricted to an a-priori 2– 7.5 s window. (B) As in A, during quiet wakefulness before the Baseline nap (n = 7 participants), with the same 0.5-s, 100-Hz pulse trains delivered in randomized order to the cymba conchae (Active) or the scapha (Sham). Because the stimulation condition (Active versus Sham) was randomized from one pulse train to the next, RR is shown without pre-stimulus baseline correction, as percentage deviation from each participant’s mean RR across all included pulse trains of both sites. The horizontal bar marks the +2.50 to +4.25 s window of the NonREM cluster in A, in which Active and Sham were compared (paired *t*-test, *t*_6_ = 3.83, *P* = .009; **Fig. S3C**). Panels A and B share the y-axis range. The beat-indexed analysis of both states is shown in **Fig. S3A, B**. (C) Stimulated spindle amplitude, averaged over the nine centroparietal channels of Fig. 4A, against the cardiac response averaged over the +2.50 to +4.25 s cluster of A; one point per recording (33 recordings from 23 participants; Active, n = 17; Sham, n = 16). Lines, least-squares fits per stimulation condition. Neither the cardiac response (*b* = −0.001 µV per % RR, *P* = .998) nor its interaction with condition (*b* = +0.372, *P* = .434; permutation tests, bracket) was significant.

If the blunting of the SO-related cardiac acceleration and the spindle reduction were two expressions of one underlying process, the two should covary across participants. They did not. In a linear-mixed effects model with the spindle amplitude averaged over centro-parietal channels and the cardiac response averaged over its 2.50–4.25 s cluster, the covariance between the cardiac response and spindle amplitude was close to zero (*b* = −0.001 µV per % RR, *t* = 0.00, *P* = .998) and also did not interact with the stimulation condition (*b* = 0.372, *t* = 0.87, *P* = .434, **Fig. 6C**). The two markers are therefore not interchangeable indices of a single process, and the cardiac response cannot be used to predict the spindle effect.

Finally, we examined whether the blunting effect of taVNS on the SO-related cardiac acceleration depends on the brain state; i.e., is specific to NonREM sleep, or is similarly observed in the wake state. To this end, we compared the heart rate response between Active and Sham stimulation conditions in a subsample of participants (n = 7) while they were awake resting (before the Baseline nap, see **Fig. 1A**). In this assessment, the same 0.5-s, 100-Hz pulse trains were delivered (in randomized order) as during sleep, but in the absence of SOs and spindles. RR intervals were processed and time-locked to pulse-train onset exactly as for the sleep recordings and compared in the 2.50–4.25 s window in which Active and Sham had differed during NonREM sleep. The pulse train was followed by a transient heart rate acceleration, i.e., a shortening of RR intervals under Sham stimulation that was attenuated under Active stimulation (**Fig. 6B, S3B**). Because no SO was present, this acceleration most likely reflects a response to the somatosensory sensation of the pulse train, which both stimulation sites produced. RR intervals 2.50–4.25 s after pulse-train onset were longer under Active than under Sham stimulation, i.e. heart rate was slower (908 vs 888 ms; mean difference +20.3 ms, 2.2 % of mean RR; *t*_6_ = 3.83, *P* = .009, d_z_ = 1.45; 7 of 7 participants; **Fig. S3C**), the same direction as the effect observed during NonREM sleep. RR intervals before the pulse train did not differ between stimulation conditions (−4 to −1 s: +0.2 ms, *P* = .97). Active taVNS pulse trains thus blunt a stimulus-locked cardiac acceleration also in the waking state, in the absence of any SO or spindle, corroborating the view that the peripheral cardiac effect of taVNS is independent of its effects on sleep spindles and SOs.

## Discussion

We stimulated the vagus nerve during sleep, in a closed loop with the endogenous SO. Each detected SO triggered an 0.5-s train of transcutaneous stimulation spanning the down-to-up transition and up-state, delivered either to the vagally innervated cymba conchae (i.e. Active taVNS) or to a non-vagal control site on the same ear (Sham). Stimulated SOs carried a larger positive up-state compared to no stimulation. Stimulated spindles were robustly reduced in amplitude by about 8 %, mainly over the right centroparietal cortex compared to both, no stimulation and Sham stimulation. The effects were confined to the SO and spindle events that were actually hit by the stimulation, and also the background NonREM EEG spectrum remained entirely unchanged. Behaviorally, the retention of recognition memory was improved across the nap under Active than under Sham stimulation, with the size of that benefit tracking the size of the spindle reduction specifically under Active stimulation. Peripherally, Active stimulation halved the heart rate acceleration that normally accompanies an SO. However, this cardiac response to taVNS was uncorrelated to the effect on spindles, and was similarly observed with taVNS pulse trains presented during quiet wakefulness. To our knowledge this study presents the first application of taVNS to the sleeping human brain with a memory outcome.^33^ Our findings indicate an opposing influence of the vagal stimulation on SOs and nested spindles that likely reflects a targeted enhancement of LC noradrenaline release which may benefit memory consolidation. Specifically, a reduction in spindle amplitude may index LC engagement, and we showed that participants with smaller stimulated spindles under Active stimulation showed less forgetting.

The increased SO up-state observed after vagal stimulation is what a noradrenergic account predicts. LC neurons are not silent in NonREM sleep; they fire phase-locked to the cortical SO, discharging preferentially along its ascending flank, at the down-to-up transition.^34^ We placed our stimulation train on precisely that flank, to mimic effects previously characterized in urethane-anesthetized rats.^37^ In these animals, brief trains of electrical stimuli applied to LC cell bodies during the up-phase prolonged the ongoing SO up-state and raised prefrontal firing by about 17 %. Notably, the effect there was confined to the stimulated event and did not carry into following ones, demonstrating the same event-boundedness we observe after taVNS.

The enhancement in SO amplitude after taVNS was statistically carried by the Active−Baseline contrast, whereas the Active−Sham contrast, although directionally identical and of comparable magnitude (median +7.1 µV) did not survive FDR correction. Hence, to further substantiate the vagal specificity of the effect, we ruled out several alternative explanations in control analyses. A recording-level confound would have also appeared in SOs of the same nap that were not stimulated, which was not detected. Also, artifacts scaling with the delivered current were excluded, as current strength did not covary with the effect across participants (ρ = +0.12), within participants (ρ = −0.04), or between conditions. Moreover, Sham used the higher mean current than Active (1.23 vs 0.98 mA), while producing the smaller effect. Given that participants felt the electrical pulse trains, a somatosensory-evoked response could have been possible, since, for instance, auditory stimulation synchronized to the SO up-state has been shown to amplify the oscillation.^32^ However, although Sham delivered exactly that sensory event at a non-vagal site, it did not differ from Baseline at any channel. The timing also argues against it, since the negative N550 component of a tactile evoked K-complex, i.e., an isolated cortical down-state,^47,48^ would fall near our up-state peak and thereby reduce rather than enhance it. Overall, the possible confounds associated with our Sham site likely compress rather than add to the Active−Sham difference. We chose the scapha over the more conventional earlobe control site, because its tissue makes the sensation more comparable to the cymba conchae, which matters with participants asleep, but it is less securely non-vagal. Cadaver dissections report the cymba conchae as vagally innervated in every specimen but a heterogeneous nerve supply across the rest of the auricle,^49–51^ so that vagal fibers at the scapha cannot be fully excluded. Partial vagal recruitment at the Sham site, indeed, would move Sham effects toward those of Active stimulation, and again reduce rather than enhance our effects.

The effect of taVNS on spindles was much more robust than that on SOs. Both effects ran in opposite direction, as expected from an ascending noradrenergic signal. Noradrenaline depolarizes thalamocortical and thalamic reticular neurons and thereby abolishes spindle generation outright in vitro.^35^ In vivo, as thalamic noradrenaline fluctuates on an infraslow (∼0.02–0.03 Hz) timescale, spindles build up when noradrenaline descends and tend to decrease when it ascends.^52,53^ Closed-loop optogenetic LC activation timed to rising sigma power suppressed spindle clustering almost completely.^52,53^ Most directly relevant to an event-level effect, spontaneous LC activity occurring during a spindle has been shown to trigger a decrease in that spindle’s power.^36^ Our stimulation pulse train began a median of 295 ms into the spindle and overlapped roughly 46 % of it, so the amplitude reduction we measure is compatible with curtailment of the later portion of the event, although not with instantaneous termination. The effect was centroparietal, where fast spindles are topographically most prominent.

taVNS enhanced recognition memory compared with Sham, which aligns with a body of literature showing more or less consistent memory enhancing effects of taVNS applied in waking participants (e.g.,^4,5,7,13^). Our result extends this line into the sleep state where consolidation is thought to be most effective and, critically, where the target system scaffolding the consolidation process – SOs and spindles - has a distinct temporal structure that can be exploited for a closed loop-stimulation approach. The association we observe between smaller stimulated spindles and less forgetting is, at first glance, surprising. Meta-analytically, spindles relate positively to later memory performance^54^ and have been associated with increased synaptic plasticity in cortical circuits.^55,56^ Spindles coupled to SO up-states predict overnight retention and clock endogenous reactivation.^30,57^ We therefore do not interpret the reduction in spindle amplitude as the cause of the memory benefit, but as marker of a noradrenaline-driven memory mechanism.

In rodent studies, both slow tonic as well as phasic event-related fluctuation in noredrenergic LC activity have been found to be associated with effects on spindles and sleep-dependent memory consolidation.^36,52,53,58,59^ Against this backdrop, a notable finding of our study is that the effects of taVNS were confined to stimulated SOs and corresponding nested spindles, while the background EEG, including unstimulated SO and spindle events, were left completely intact: slow wave power, sigma power, the aperiodic exponent, the amplitude of every spindle and SO the stimulation did not hit, sleep architecture, and tonic cardiac autonomic balance were all unchanged. This is the profile of an intervention that deepens the noradrenergic fluctuation rather than flattening it; and the central claim of Kjaerby et al.^53^ is precisely that memory depends on the amplitude of noradrenaline fluctuations rather than on its absolute level. In this perspective, the reduction in amplitude of SO-nested spindles can be considered the local, momentary footprint of each noradrenergic transient, and its magnitude in a given participant indexes potentially how effectively that participant’s vagal afferents engaged the LC to enhance memory consolidation. Under Sham, where no such noradrenergic transients were induced, the same spindles showed no detectable relationship with memory (ρ = −0.058, n = 19). This does not necessarily contradict previous reports of spindle–memory associations: these mostly concern spindle density or power across a night rather than the amplitude of a small subset of spindles, and they are small to moderate in size and weaker for declarative than for procedural memory,^54^ so that our sample of 26 participants could not have excluded an association of that size. In this view, the memory benefit would be delivered by noradrenaline acting where consolidation happens rather than by the spindle. In line with this view, VNS enhanced synaptic long-term potentiation in the hippocampus and memory through noradrenaline and β-adrenergic receptors, an effect abolished by propranolol,^60^ and optogenetic silencing of the LC blocks VNS-induced memory enhancement outright.^61^

Alternatively, one might link the memory effect of closed-loop vagal stimulation to the refractoriness of spindles. Spindle events are followed by a refractory period of roughly 5 - 10 s,^40,41^ and a smaller stimulated spindle may simply leave the thalamocortical network less refractory allowing for more subsequent spindles and associated memory reactivations. However, overall spindle density was closely comparable between stimulation and Baseline control conditions. Also spindles beginning in the 5-s interval after a pulse train were neither more frequent under Active stimulation than under Sham, nor reduced in amplitude, and participants whose stimulated spindles were most reduced showed no corresponding increase in post-stimulation spindle rate (ρ = +0.06). The refractoriness account therefore does not explain the association we observe. Nevertheless, future studies using closed-loop taVNS to directly target isolated spindles may help disentangle the respective contributions of spindle changes and noradrenergic stimulation to the effects of taVNS on memory.

Our cardiac data provide a manipulation check for the vagal response to our stimulation. Active stimulation roughly halved the heart rate acceleration accompanying SOs, in comparison with the Sham condition. Because Active and Sham delivered matched somatosensory input, this is positive evidence that the cymba conchae electrode site engaged the vagus. Interestingly, the cardiac effect of taVNS was independent of its effect on spindles, and was similarly observed when taVNS was applied during quiet wakefulness, i.e., in the absence of SOs or spindles. Indeed, the direction of the cardiac effect contradicts a mediation via LC activation. Closed-loop optogenetic LC activation during NonREM sleep accelerated heart rate;^62^ whereas our stimulation blunted a somatosensory-induced acceleration. Nor is the effect latency that of a direct cardiac vagal efferent action: parasympathetic effects on the sinus node are near-immediate,^63^ whereas our effect emerged +2 to +4 s after pulse-train onset. Both the timing and the form of the effect, i.e., a reduction of an existing heart rate acceleration, instead point to sympathoinhibition relayed centrally, possibly at the level of the NTS. Afferent vagal stimulation resets the baroreflex neural arc, i.e. the central translation of baroreceptor input into sympathetic outflow, and dose-dependently inhibits sympathetic nerve activity on exactly this timescale.^64^

We therefore propose a two-arm account for our central and peripheral effects of taVNS, with the NTS, the first central relay of auricular vagal afferents,^8^ as the branch point of projections, ascending to the LC and then to thalamocortical networks, and descending via the caudal to the rostral ventrolateral medulla, the pathway through which baroreceptor and vagal afferent input inhibits sympathetic outflow.^64,65^ One taVNS pulse train can drive both arms. In this view, the cardiac blunting is the efferent arm, i.e. NTS-relayed sympathoinhibition rather than a direct cardiac vagal action, in line with its latency and with the reduced muscle sympathetic nerve activity during auricular vagus nerve stimulation,^66^ while the spindle reduction is a separate, central consequence of the same stimulus, most likely a perturbation of the SO up state-related spindle coupling mediated through a transient enhancement of LC noradrenergic activity.

Our findings have several implications for future work. First, because taVNS was delivered only at detected SOs, we cannot determine whether SO phase targeted by the stimulation is critical to the behavioral effect, or whether the same number of pulse trains distributed randomly through NonREM sleep would have the same effect. A NonREM random stimulation condition would settle this, and a down-state-synchronized stimulation condition could test phase specificity directly against the prediction that mistimed noradrenaline is not merely ineffective but harmful.^67^ Second, the stimulation parameter space of taVNS is very extensive and should be further explored. In humans, taVNS at the cymba conchae evokes strongest brainstem fMRI response at 100 Hz in the NTS and LC, stronger than at 2, 10 or 25 Hz.^68^ Brief 0.5-s trains of stimulation as used here, drive rapid, phasic LC firing at currents as low as 0.1 mA, and varying pulse frequency changes the timing rather than the total amount of that phasic activity.^69^ Thus, our 100 Hz stimulation likely compresses the driven LC output into the narrow SO-upstate window our closed-loop design required. Nonetheless, the taVNS memory literature has converged on a 25 Hz stimulation frequency with continuous or multi-second trains.^3^ The frequency × intensity × duration space contains many alternatives for further investigation. Whether the effect is larger from the right ear is likewise open: laterality in VNS derives historically from cardiac safety concerns rather than efficacy data, and the right cervical vagus carries more tyrosine-hydroxylase-positive fibers than the left.^70,71^ Third, our sample was mixed-sex but not powered to examine sex as a moderator, although sex modulates the cardiovascular and parasympathetic response to VNS in both rodents and humans.^2^

In conclusion, closed-loop taVNS during sleep shapes the thalamocortical oscillations that carry NonREM memory consolidation, shifting them in opposite direction: it enlarges the SO up-state while reducing the amplitude of nested spindles. At the same time, taVNS enhanced memory retention, an overall pattern likely reflecting an acutely stimulating effect of closed-loop taVNS on noradrenergic LC activity. Our findings thus establish closed-loop taVNS as a viable approach to probing LC noradrenergic function during human sleep, with potentially important clinical implications for the treatment of sleep-related disorders.

## Methods & Materials

### Participants

Healthy young adults were recruited via the University Tübingen mailing system and screened by telephone interview. Eligible participants were 18–30 years old, of normal body weight (BMI 19–25 kg m−2), physically active (≥3 h per week), had normal or corrected-to-normal vision and a resting heart rate of 50–80 bpm, and napped habitually (≥3 times per week). Exclusion criteria were an irregular sleep–wake rhythm or habitual sleep onset outside 22:00–24:00 in the preceding four weeks; shift work or transcontinental travel (>4 time zones) in the same period; any current or past psychiatric, psychological or neurological diagnosis or treatment; physical illness, in particular cardiovascular or neurological disease or a sleep disorder; COVID-19 within the preceding six months; concurrent participation in brain-stimulation or pharmacological studies; and regular medication other than hormonal contraceptives, vitamin supplements or thyroid medication. Participants abstained from alcohol for 24 h, caffeine for 12 h and recreational drugs for four weeks before each session. The study was approved by the ethics committee of the Medical Faculty of the University of Tübingen and the University Hospital Tübingen (193/2024BO1) and was conducted in accordance with the Declaration of Helsinki. All participants gave written informed consent and received financial compensation. Participants were instructed to go to bed at approximately 23:00 on the night before each session, to get up at 06:00 on the day itself, to refrain from strenuous physical activity, and to abstain from caffeine and alcohol on the day of the session. Only non-smokers took part.

Of 30 individuals who entered the study, two were excluded at screening and one withdrew after the Baseline nap during the protocol, leaving 27 completers. One further participant was excluded from all analyses because amplitude-scaling errors in their recordings rendered every amplitude-based measure non-comparable with the rest of the sample, yielding a final sample of 26 (age 24.20 ± 2.63 years, range 20–29; 16 female); 25 completed all three sessions and one completed the Baseline and Sham sessions only. All 26 participants were retained: condition effects were estimated with linear mixed models with a random intercept per participant, which use all available sessions, so this participant contributed Baseline and Sham data without requiring a matched Active session. Condition order, and the pairing of condition with the image category of the memory task, were counterbalanced (13 participants received Active stimulation first, 13 Sham). Because event-locked analyses are only possible with a sufficient number of events, for sleep-EEG and ECG analyses, we set a threshold of 20 stimulations. Sample sizes therefore differ between analyses and are given in each figure legend.

### Design and general procedure

The experiment followed a randomized, within-participant crossover design comprising three sleep laboratory visits: a Baseline session, followed by two test sessions, starting at least 3 days after the Baseline session, and spaced by at least 14 days. Participants were allocated by block randomization counterbalancing both, condition order and material. At the Baseline session (scheduled 10:00–15:00) participants gave written informed consent and underwent a brief physical examination (height, weight, head circumference, resting blood pressure and heart rate) and completed questionnaires (Beck Depression Inventory [BDI]; Perceived Stress Scale [PSS]). Electrodes for EEG and ECG were applied, followed by the two taVNS electrode pairs on the left ear (see below for details). Additionally, electrodes were applied for respiration, electrogastrography and skin conductance measurements (not reported here),

Stimulation intensity was titrated separately for each site on a visual analog scale. After eating a standardized snack and completing pre-nap questionnaires (Stanford Sleepiness Scale [SSS]; Mehrdimensionaler Befindlichkeitsfragebogen [MDBF], i.e., the Multidimensional Mood Questionnaire), participants took a 90-min nap (13:00–14:40) with full polysomnography and real-time SO detection but without stimulation. This session thus served two purposes: habituation to sleeping in the laboratory and the stimulation-free Baseline recording.

The Baseline session additionally included a 60-min wake stimulation control experiment (11.00-12.00) one hour before the Baseline nap, which provided the data for the wake cardiac control analysis. During quiet wakefulness, with ECG recorded as during the naps, participants received 240 stimulation trains of 0.5 s duration (300-µs pulse width): 30 for each combination of stimulation site (cymba conchae, scapha) and stimulation frequency (25, 50, 100 and 200 Hz), in fully randomized order over six blocks, with trains separated by at least 11 s (median 13.8 s). Participants rated the perceived intensity intermittently throughout the session, and intensities were titrated individually to match perceptually between the two sites. Of the data recorded in this experiment, only the ECG during the 100-Hz trains, the frequency used during sleep, is analyzed here.

The two test sessions followed an identical schedule (10:30–16:15) except that they did not include the wake control experiment). After questionnaires and electrode application, participants completed a psychomotor vigilance task (PVT), then familiarization with (20 min) and learning of (40 min) the image–verb associations, a 10-min Tetris distractor, and immediate retrieval of half the pairs (12:30–12:50). After a snack, the electrode for that session’s stimulation site was attached (Active: cymba conchae; Sham: scapha; the other site was not fitted), and stimulation intensity was re-titrated at that site only, at 100 Hz, on a visual analog scale (0 = ‘I don’t feel anything’ to 5 = ‘painful’). Participants were not told which ear site was considered active. This was followed by pre-nap questionnaires (SSS, MDBF). Participants then napped for 90 min (13:00–14:50) with closed-loop stimulation, which was enabled once the online detection reached a criterion of three delta waves per 15 s. After waking, participants completed post-nap questionnaires (SSS, MDBF, Pittsburgh Sleep Quality Index [PSQI], State-Trait Anxiety Inventory [STAI], and Sleep Hygiene Scale [SHS]), a second PVT, delayed retrieval of the remaining pairs (15:10–15:30), and a localizer task. This study focused on the memory task (immediate and delayed retrieval), the polysomnographic and ECG recordings of the naps, and the ECG of the wake stimulation control experiment; the PVT, the questionnaires and the localizer task were not analyzed.

### taVNS equipment and setup

Stimulation was delivered by a Digitimer DS8R constant-current stimulator (Digitimer Ltd, Welwyn Garden City, UK), triggered by an Arduino UNO Rev3 (8-bit ATmega328P microcontroller) that received the trigger from the online slow-oscillation detection (see below) and generated the pulse train. Each trigger produced an 0.5-s train of 50 biphasic square-wave pulses at 100 Hz with a pulse width of 300 µs. The hardware delay between the detection trigger and the start of the pulse train was measured from the recorded stimulation artifact and was stable within a given recording and ranged from 40 to 130 ms, with a median of 60 ms.

Stimulation was applied to the left ear through two bipolar electrode pairs: Active stimulation at the cymba conchae, which is innervated by the auricular branch of the vagus nerve, and Sham stimulation at the scapha, which lacks vagal innervation. Electrodes were neonatal Ag/AgCl electrodes cut in-house to 4 x 4 mm to fit the target site, following Wienke et al.^72^. The anode was placed rostral to the cathode. After the skin was cleaned, the sticky electrodes were applied to the skin and additionally fixed with Otoform A-Flex (Dreve Otoplastik), a two-component silicone impression material that is applied as a soft paste and cures in place. This conforms to the individual anatomy of the conchae and holds the electrodes in stable contact with the skin throughout the nap, does not run into the ear canal, and can be removed in one piece afterwards.

Stimulation intensity was titrated individually for each site before the respective nap on a visual analog scale, to a level that was clearly perceptible but not painful, as is common in taVNS research,^73^ and was then held constant for the whole nap. Across all sessions of the final sample, the intensity used during the nap was 1.01 ± 0.42 mA for Active and 1.27 ± 0.44 mA for Sham stimulation (mean ± s.d.); the Sham site required a higher current in 16 of 25 participants, consistent with the cymba conchae being the more sensitive site at matched perceived intensity.

### Real-time SO event detection

SOs were detected online in OpenViBE^74^ (https://openvibe.inria.fr/) using a MATLAB scripting box, adapted from the closed-loop algorithm of Ngo et al.^32^. The EEG was streamed to the box from channel Fz and band-pass filtered online at 0.3-4 Hz (4^th^ order, Butterworth), and each incoming sample was passed through a simple state machine.

Detection proceeded in two steps. The detector was first armed when the filtered signal was positive, ensuring that each detection began from a fresh cycle rather than mid-trough. It then triggered on the downward crossing of a fixed amplitude threshold of −75 µV, that is on the descending flank of the SO and shortly before its negative peak. No further criterion was imposed: the algorithm did not wait for the trough itself, for the return to positive voltage, or for a minimum event duration. On each trigger, a marker was written to the EEG recording and a pulse was requested from the stimulator; detection was then suspended for a refractory period of 5 s before the detector re-armed. Because the trigger anticipates rather than follows the negative peak, and because the stimulator added a fixed delay (median 60 ms; see above), the stimulation train was positioned across the down-to-up transition and the up-state. When troughs were identified offline, the detection trigger occurred a median of 20 ms before the trough, and the first delivered pulse a median of 40 ms after it, such that the 0.5-s pulse train covered approximately the ascending flank and the up-state peak.

Using a single amplitude threshold rather than a compound criterion means that the detector fires on any sufficiently large negative deflection, including delta waves that do not develop into a full SO. Online detections were therefore verified offline against the automatic slow-oscillation detection (see below), and the proportion of delivered stimulations falling on an offline-confirmed SO is reported as detection precision (see **Fig. 1D**).

### Image-verb association memory task

Episodic memory was assessed with an adapted version of the image–verb association task of Schreiner et al.^30^, programmed in MATLAB with Psychtoolbox-3. Each test session used one image category — everyday objects or natural scenes — so that the two sessions of a participant drew on separate material; category order was counterbalanced together with stimulation condition (see above). Images were presented at 200 × 200 pixels, text in 25-pt Arial, and all events were triggered to the concurrent EEG recording.

During familiarization, participants saw 130 images one at a time for 2.5 s each, separated by a fixation cross of 1.5 s jittered by ±100 ms, with the name of the depicted object or scene printed below the image so that later recall could be scored against a known label. Ten of the images depicted odd or implausible exemplars and required a key press; the sequence always began with one of these. The remaining 120 images — 60 natural and 60 artificial for the object version — were the to-be-learned items.

At encoding, each of these 120 images was paired with a verb drawn at random from a verb pool. A trial began with a jittered fixation cross (1.5 s ± 100 ms), followed by the verb alone for 1 s and then the image for 4 s. Participants were informed about memory testing and at encoding, were asked to form a vivid mental association between verb and image and then to judge the combination as realistic or bizarre by key press. The full set of 120 pairs was presented twice in two consecutive runs. Encoding was followed by a 10-min Tetris distractor.

Retrieval used 180 verbs: the 120 encoded verbs plus 60 new verbs from the same pool as lures. These were divided into two tests of 90 trials each (60 old, 30 new), one administered before and one after the nap, so that each learned pair was tested only once and the post-nap test was not contaminated by pre-nap retrieval practice. On each trial a fixation cross (1.5 s ± 100 ms) was followed by the verb for 3 s; participants then made an old/new recognition judgment within 10 s, and for verbs endorsed as old typed the name of the associated image within a further 10 s, after which the next trial began 2 s later. A category localizer task followed the post-nap test; it was not analyzed here.

### Behavioral outcome measures

Memory measures followed Schreiner et al.^30^. Recognition memory was quantified as the sensitivity index d′, that is z(hit rate) − z(false-alarm rate), according to signal detection theory. Proportions of 0 and 1 were replaced by 1/2N and 1 − 1/2N respectively, with N the number of trials contributing to that proportion;^75^ because our test comprised 60 old and 30 new verbs rather than the 60/60 split of the original study, N was 60 for the hit rate and 30 for the false-alarm rate. As a robustness check, d′ was recomputed with the log-linear correction, in which 0.5 is added to both counts and 1 to both totals for every cell; this did not change any conclusion.

Associative memory was quantified as cued recall, the proportion of correctly recalled images relative to the number of verbs correctly endorsed as old, that is (recalled images / hits) × 100. Trials on which participants indicated that they could not recall the image remained in the denominator and were scored as incorrect, so that recall is conditional on recognition rather than on an attempted response.

Both measures were obtained separately before and after the nap, and the change across the nap (post-sleep minus pre-sleep) served as the primary outcome, since each learned pair was tested only once and the two tests therefore draw on independent halves of the learned material. We did not compute Schreiner’s retention index (i.e. the proportion of post-sleep recall out of hits relative to pre-sleep recall out of hits, (recall post / recall pre) × 100) because the index is undefined when nothing was recalled before the nap, which occurred in one session, and is unstable when pre-sleep recall is very low.

Typed recall responses were scored by Schreiner’s criteria: a trial counted as correct if the participant typed the caption shown during familiarization, or if the typed description unambiguously identified the pictured item. Scoring was implemented deterministically in two stages. Mechanical rules, such as normalization of case, umlauts, punctuation and spacing, orthographic variants, inflections and recognized “don’t know” responses, resolved the large majority of trials. Responses naming only a superordinate category, several candidates without commitment, or a description that did not identify the exemplar were counted as incorrect.

### Sleep-EEG recordings and preprocessing

EEG was recorded with an Brainvision system (Brain Products GmbH, Gilching, Germany) using an actiCHamp amplifier recording data from 64 active channels (actiCap, 10–20 layout) at 1000 Hz. Channels FT9/FT10 were used for electrooculography (EOG) and T7/T8 for electromyography (EMG), leaving 58 scalp channels. Data were band-pass filtered 0.3–35 Hz (3rd-order Butterworth, zero-phase two-pass), re-referenced to the linked mastoids (TP9/TP10) and resampled to 250 Hz. Sleep was scored visually by two experienced scorers in 30-s epochs according to established guidelines;^76^ all event analyses were restricted to N2 and N3. TST was calculated as time spent in stage 1, 2, SWS, and REM sleep. WASO was defined as the time participants were awake between sleep onset and final awakening (**Supplementary Table S2**).

### Stimulation artifact detection

Because the online detection marker preceded the pulse train by a variable hardware delay (see taVNS equipment and setup), the onset of every pulse train in the Active and Sham recordings was determined offline from the stimulation artifact in the EEG, using custom Python code based on MNE-Python^77^ and SciPy.^78^ The raw signals of the 58 scalp channels were high-pass filtered at 120 Hz (4th-order Butterworth, zero-phase forward–backward), which removes the EEG but retains the broadband artifact of the 300-µs pulses, and were then full-wave rectified. The rectified data were epoched from 0 to 1 s after each detection marker and combined into a single envelope by taking the Euclidean norm across channels at each sample, smoothed with a 10-sample moving average. Each epoch’s envelope was min–max normalized to the range 0–1 and clipped at 0.3. As a result, the amplitude modulation of the artifact over the course of the train no longer affected the estimate, and the envelope approximated an on–off step. A boxcar of fixed 0.5-s duration (the nominal train length) and height 0.3 was then fitted to the clipped envelope by least squares, with train onset as the only free parameter. The onset was constrained to 10–200 ms after the detection marker and initialized at the steepest rise of the envelope within the first 200 ms. The fitted onset and onset + 0.5 s were stored as pulse-train onset and offset markers; they define the delivered pulse to which all stimulation-locked analyses in Active and Sham were aligned, and the detection-to-pulse delays reported above. No current was delivered in the Baseline nap, so there was no artifact; there, stimulation onsets were reconstructed from the detection markers as described under Event classification.

### NonREM power spectra and aperiodic exponent

NonREM power spectra were computed for each participant, condition and channel with Welch’s method over N2 and N3 sleep, using the Sleeptrip toolbox.^79^ Each continuous stretch of scored N2/N3 sleep, excluding epochs marked as artifact, was divided into 4-s segments starting at the onset of the stretch, with 50 % overlap between consecutive segments, and each segment was Hanning-tapered before the Fourier transform (0.5–30 Hz). To remove the stimulation and the immediate response to it, we defined a 0.6-s exclusion window around every pulse train, from 0.05 s before its onset to 0.05 s after its end, locked to the delivered pulse in Active and Sham. In Baseline, where no pulse was delivered, the window was placed at the time the pulse would have occurred, i.e. at SO detection plus the participant’s median detection-to-pulse delay, so that windows were excluded in all three conditions. Any segment that overlapped an exclusion window was discarded as a whole rather than truncated, so no spectrum was estimated from segments with excised samples or spliced edges. Within each channel, segments whose 15–30 Hz power exceeded ten times that channel’s median across segments were discarded as artifact-contaminated, unless fewer than 30 segments would have remained. The spectrum was the mean over the remaining segments.

The aperiodic component was parameterized with specparam,^80^ fitted separately to the spectrum of each channel, participant and condition over 5–30 Hz. The lower bound excluded the slow-wave range, and fitting up to six Gaussian peaks (peak width limits 1–8 Hz, minimum peak height 0.05, peak threshold 2 SD) jointly with a fixed (knee-free) aperiodic component prevented the alpha and sigma peaks from biasing the exponent. Before fitting, the known amplitude response of the preprocessing band-pass filter (3rd-order Butterworth, 0.3–35 Hz, zero-phase) was divided out of each spectrum, because it attenuates power by up to 2.8 dB at 30 Hz and would otherwise steepen the fitted exponent. For the global test, the exponent was averaged across channels per participant and condition.

### Offline spindle and SO detection

Spindle and slow-oscillation (SO) events were detected automatically using the Sleeptrip toolbox^79^ and the Python implementation of FOOOF^80^ (v3.8). For each participant, we first estimated the individual spindle peak frequency (14.01 ± 0.49 Hz, range: 13.17 – 14.92 Hz) by fitting and subtracting the aperiodic 1/f component of the N2/N3 power spectrum over Cz/Pz with a Lorentzian function, then iteratively applied Gaussian fits to the remaining periodic peaks. Spindles were detected with “st_spindles” in all 58 channels in the band-pass filtered signal around this personalized peak (±2 Hz, 4th-order zero-phase Butterworth). Thresholds were 1.25 SD of the filtered signal for both the event boundaries and the criterion peak, with a duration of 0.4–3 s and a peak-to-trough amplitude of at most 200 µV. For each individual and channel we derived the spindle density (#/min), amplitude (µV), frequency (Hz) and duration (s). SOs were detected with SleepTrip’s “st_slowwaves” on all 58 channels in N2 and N3, using a 0.3–4 Hz detection filter, a 0.5–1.25 Hz frequency criterion, and amplitude and down-peak thresholds of 1.25 × the mean of the respective channel in that recording. For detected SOs we obtained for each individual and channel, the SO density (#/min), amplitude (µV), slope (µV/s) and duration (s).

### Event classification

Spindles and SOs were classified into stimulated events (i.e. a stimulation onset falls within the event’s start–end interval), post-stimulation events (i.e. the event begins within the 5-s inter-stimulus interval (ISI) after a stimulation but contains no stimulation onset), and unstimulated events (i.e. all remaining events).

For Active and Sham, stimulation timing was defined by the delivered pulse, derived from the stimulation artifact. During the Baseline nap, the online SO detection ran exactly as in the test sessions, but no current was delivered, so only the detection markers were available. To reconstruct stimulation onsets that include the hardware delay, we added to each Baseline detection marker the participant’s average delay between SO detection and delivered pulse in the Active and Sham sessions.

### Event-locked averages

Spindle and SO averages were computed on the continuous recording, cut around each event and averaged first within a participant over conditions and channels and then across participants. Slow-oscillation averages were locked to the negative peak, epoched −2.5 to +2.5 s and corrected to a pre-SO baseline (−2 to −1 s). Spindle averages were locked to the spindle trough, band-passed into that participant’s own spindle band, epoched with 1.5 s of data padding that was discarded after filtering, and demeaned rather than baseline-corrected, a spindle being too short to afford a clean pre-event baseline.

### ECG preprocessing and R-peak detection

ECG was recorded alongside the EEG at 1000 Hz and was read for these analyses directly from the raw BrainVision files before EEG preprocessing. Signals were cleaned with a 5th-order 0.5 Hz Butterworth high-pass filter and a 50 Hz powerline notch (NeuroKit2, ‘ecg_clean’, method “neurokit”). Lead polarity was checked from the median signal value at the detected peaks in robust units and inverted leads were flipped. R peaks were detected with ‘ecg_peaks’ (method “neurokit”) and cross-checked against an independent wavelet-based delineator;^81^ agreement within 50 ms, after removal of the constant offset between the two detectors’ definitions of the peak, and the ratio of beat counts were recorded for every recording. Beat series were then corrected with ‘signal_fixpeaks’ (method “Kubios”,^82^ iterative), the algorithm of Lipponen and Tarvainen^83^, which classifies each beat as ectopic, missed, extra or long/short and deletes or inserts beats accordingly. RR intervals at corrected or implausible beats were replaced by cubic-spline interpolation over the surrounding clean RR series, following Naji et al.^46^. An interval was treated as implausible if it fell outside 0.30–2.00 s, deviated by more than 40 % from the local median of the five intervals either side, or spanned a seam between recording segments. Per-beat signal quality was scored as the correlation with an averaged QRS template, and every recording was inspected visually; recordings or time windows judged unusable at that stage were excluded. Across recordings, a median of 0.56 % of RR intervals was interpolated (range 0–21.9 %; 1.5 % of all intervals).

### Heart rate and heart rate variability measures

For the stimulation-locked cardiac response, the RR series was epoched on the delivered pulse from −20 to +30 s and expressed as percentage deviation from a pre-stimulus baseline, in two parallel representations: time-indexed, resampled to 4 Hz, and beat-indexed, one measured RR interval per beat relative to the beat containing pulse-train onset. Because the closed-loop protocol enforces a 5-s minimum inter-stimulus interval, the −4 to −1 s window was used as the primary pre-stimulus baseline, being stimulation-free by construction for essentially every event. Cardiac phase at pulse-train onset was computed from the uncorrected detector output, since it is interpretable only when the preceding R peak is a measured rather than a repaired beat.

For the wake control analysis, ECG from the wake stimulation session was preprocessed with the identical pipeline. As for the sleep recordings, pulse-train onset was determined from the stimulation artifact in the EEG (first pulse of the train), and the inter-pulse interval of every train was checked against the logged stimulation frequency. The RR series was epoched on pulse-train onset in the same way as for the sleep recordings, and only 100-Hz trains, the frequency used during sleep, were analyzed. Because stimulation site was randomized from train to train, any carry-over from the preceding train was balanced between sites; the response was therefore quantified without pre-stimulus baseline correction, as the mean RR interval 2.50–4.25 s after pulse-train onset, the extent of the cluster in which Active and Sham had differed during NonREM sleep. Values were averaged across trains for each participant and site. The analysis included the 12 participants of the final sample, following the inclusion rule for event-locked analyses, those with more than 20 trains per site (n = 7). For display, RR is expressed relative to each participant’s mean RR (Fig. S3).

Frequency-domain HRV was computed over non-overlapping 5-min windows placed inside contiguous bouts of clean NREM sleep, defined as N2 or N3 epochs carrying no scored arousal of either type (results are reported in the Supplementary Results). A window was rejected if it contained fewer than 100 beats, more than 10 % interpolated RR intervals, or a segment seam. Spectral power was estimated with NeuroKit2’s ‘hrv_frequency’ (Welch), giving low-frequency power (LF, 0.04–0.15 Hz) and high-frequency power (HF, 0.15–0.40 Hz) in ms². Because both are strongly skewed, LF, HF and the LF/HF ratio were log-transformed, and normalized units LF/(LF+HF) and HF/(LF+HF) were computed in addition, as these are scale-free and separate a shift in autonomic balance from a shift in total variance.

### Statistical analysis

Analyses were carried out in MATLAB R2025b (‘fitlme’) and in Python 3 with statsmodels 0.14.6, scipy 1.16.3 and numpy 1.26.4; spectral parameterization used specparam 2.0.0rc6 and cardiac processing NeuroKit2 0.2.10. All tests were two-sided and used α = 0.05.

Because participants contribute unequal numbers of conditions (see participants section), every condition comparison was tested with a random-intercept linear mixed model of the general form:

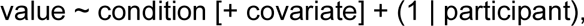

fitted with restricted maximum likelihood. Denominator degrees of freedom were obtained by Satterthwaite approximation. Omnibus effects of condition are joint tests of both condition coefficients. Effect sizes for these models are given as the contrast standardized by the model-implied total standard deviation, √(τ² + σ²). The proportion of N3 sleep differed between naps (Table S1) but was not included as a covariate in the sleep-EEG models. N3 is scored on the basis of slow-wave activity, the very activity analyzed in the sleep EEG, so adjusting for it would partly remove the effect of interest. The cardiac models, whose outcome does not enter sleep scoring, did include an N3 covariate (the fraction of events in N3; see below).

Analyses distributed over the 58 scalp channels were corrected with the Benjamini–Hochberg false-discovery rate (FDR) across channels, applied separately within each family of parameter × event class × contrast and never pooled across families; channels with *q* < .05 are marked in the topographies. For illustration, the event-locked waveforms in Fig. 3 and Fig. 4B were averaged over the channels at which a contrast survived FDR correction; for Fig. 3, the same model was fitted every 20 ms to these channel-averaged traces to obtain the condition means (± SE) shown. Because these channels were selected on the effect under test, these waveforms were neither corrected over time nor used for inference. The spindle-band RMS amplitude and the peak-to-trough amplitude in Fig. 4C–E were instead averaged over all 58 channels, without channel selection (in each participant and nap over the channels with at least five events). The same model was fitted every 20 ms to the RMS traces (condition means ± SE; contrasts with 95 % CI, Satterthwaite degrees of freedom), and the contrasts were cluster-corrected over time as described below; the all-channel peak-to-trough amplitude was tested with the same model (omnibus test and pairwise contrasts). Analyses distributed over a continuous axis, i.e. frequency for the power spectra, time for the spindle RMS amplitude, and time or beat lag for the cardiac response, were corrected by cluster-based permutation. A model was fitted at every point of the axis, contiguous points of the same sign exceeding a cluster-forming threshold of |*t*| > *t*_crit_(α = 0.05, two-sided) were grouped, and the cluster statistic was the summed *t*. The null distribution was the largest absolute cluster statistic per permutation over 5,000 permutations in which condition labels were exchanged within participant, and the cluster *P* value was (1 + #{null ≥ observed}) / (n permutations + 1).

For the spindle RMS amplitude, a participant’s single available nap of the two contrasted conditions was also relabeled, and the model, including its variance components, was refitted in every permutation. Comparisons of sleep architecture across the three naps were FDR-corrected across the sleep measures listed in Table S1, separately for the six duration measures in minutes (TST, WASO, N1, N2, N3, REM) and the five percentage measures (WASO, N1, N2, N3, REM), with follow-up pairwise contrasts reported uncorrected.

Relations between a stimulation effect and delivered current, stimulation count or event count were tested with Spearman rank correlations, across participants and, where intensity differed between sites within a participant, on the within-participant Active−Sham difference. These are follow-up tests of specific alternative explanations and are reported uncorrected.

Recognition d′ and cued recall were analyzed with the general model over all 51 participant × condition cells, separately for the pre-nap value and for the change across the nap (post minus pre), fitted with statsmodels MixedLM. The reported *P* value is the Wald z. Because 11 of the 102 cell × test observations had a false-alarm rate of exactly zero, d′ was also recomputed with the log-linear correction, which does not change the conclusion.

The relation between stimulated spindle amplitude and memory was tested with:

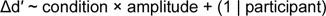

over the cells carrying a stimulated spindle on at least one channel of the centroparietal cluster, with amplitude mean-centered so that the condition term reads at an average spindle. Because the cluster was defined on the Active−Sham EEG contrast, the condition main effect in this model is not interpretable; memory is an independent measurement, so the amplitude terms are. The within-condition associations are reported as Spearman correlations.

The stimulation-locked RR response was analyzed at cell level, one observation per participant × condition per lag, as:

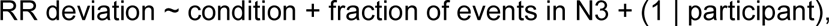

with the N3 covariate included because Sham naps contained lighter sleep. Models were fitted at every lag and cluster-corrected over the lag axis as described, with condition relabeled at the recording level within participant Whether the cardiac and spindle effects covaried was tested with the same model form, relating cluster-averaged spindle amplitude to the cluster-averaged cardiac response and its interaction with condition. Frequency-domain HRV outcomes (log LF, log HF, log LF/HF) were compared between conditions with the same cell-level model. For the wake control analysis, the Active−Sham difference in mean RR interval 2.50–4.25 s after pulse-train onset was tested with a two-sided paired t-test across participants (n = 7) and with an exact permutation test over all 2^7^ within-participant sign flips; as a single confirmatory comparison it was not corrected for multiple comparisons.

## Data Availability

All main behavioral outcomes and preprocessed EEG/ECG datasets are accessible on Zenodo (https://doi.org/10.5281/zenodo.24513910).

## Code Availability

All custom computer code used to generate results reported in the manuscript that are central to the main claims are available on GitHub (https://github.com/LisaBastian/tVNSleep/).

## Declaration of generative AI and AI-assisted technologies in the manuscript preparation process

During the preparation of this work, the authors used Claude (Anthropic), accessed through Claude Code, to edit the manuscript text for language, clarity and consistency, to draft figure legends, to check reported statistics against the analysis output, and to summarize relevant literature. The authors reviewed and edited the output as needed and take full responsibility for the content of the published article.

## Acknowledgements

We thank Christian Wienke for the helpful suggestions on the taVNS equipment and Ulf Ziemann for temporarily replacing broken hardware. This study was supported by grants from the Deutsche Forschungsgemeinschaft (DFG Bo 854/18-1) and the European Research Council to J.B. (ERC AdG 883098 Sleep Balance).

## Author Contributions (CRediT)

**L.B.:** Writing– original draft, Writing– review & editing, Project Administration, Visualization, Software, Methodology, Formal analysis, Data curation, Investigation, Conceptualization. **T.N.:** Conceptualization, Software, Validation, Writing– review & editing, Data curation, Project administration, Investigation. **H.V.N.:** Conceptualization, Resources, Methodology. **E.R.:** Data curation, Investigation. **N.K.:** Conceptualization, Writing– review & editing. **S.M.:** Conceptualization, Resources, Supervision, Writing– review & editing **P.F.:** Conceptualization, Resources, Supervision, Writing– review & editing. **J.B.:** Writing– review & editing, Resources, Project administration, Funding acquisition, Conceptualization.

