## Supplementary Information for "Human vagus nerve stimulation locked to sleep slow oscillations improves memory"


This PDF file includes:
Supplementary Results
Supplementary Figure 1 to 4
Supplementary Table 1 to 2

### Supplementary Results

#### Beat-indexed cardiac response during NonREM sleep

Because RR is updated once per heartbeat rather than on a fixed clock, and resting RR ranged from 0.78 to 1.39 s (77 to 43 bpm) across this sample, we repeated the analysis of **Fig. 6A** in a beat-indexed frame, in which each epoch carries one measured RR interval per beat relative to the beat containing pulse-train onset (**Fig. S3A**). This frame reproduced the Active versus Sham effect: the cluster emerged at beats +3 to +4 (+1.68 %, $P = .017$, 5,000 permutations), which at the median RR of 0.98 s corresponds to 2.9–3.9 s and converges with the time-indexed estimate. Relative to Baseline naps, Active stimulation produced a larger late deceleration (beats +5 to +6, +1.45 %, $P = .032$), a component that did not distinguish Active from Sham and is therefore attributable to the somatosensory input common to both.

#### Tonic autonomic balance

To examine whether taVNS – beyond its blunting effect on the SO-associated heart rate acceleration – influenced the tonic autonomic balance across the nap, we analyzed high-frequency (0.15–0.40 Hz) and low-frequency (0.04–0.15 Hz) power of the RR series during the nap. Neither band nor their ratio differed between stimulation conditions (all $P > .16$), and comparisons against Baseline were likewise null (all $P \geq .40$ for HF and LF; Fig. S4), suggesting that the autonomic effects of closed-loop taVNS were restricted to the immediate response to the pulse trains.

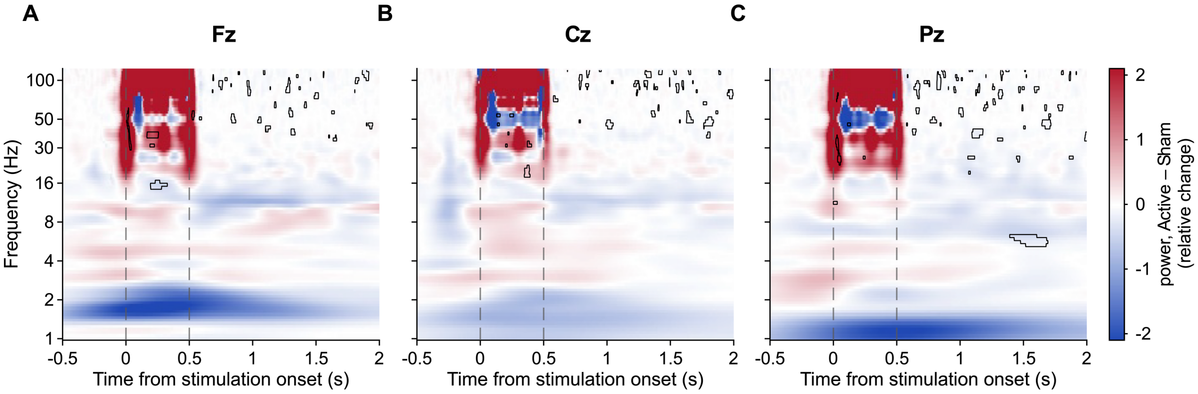


**Figure S1. Stimulation-locked time-frequency power does not differ between Active and Sham stimulation.**
(A–C) Difference in time-frequency power between Active and Sham stimulation (Active − Sham) at Fz (A), Cz (B), and Pz (C), time-locked to the onset of the delivered stimulation train (0 s). Power was computed as in Figure 1E (superlet transform, 1–120 Hz, linked-mastoid reference, no notch filter), expressed as relative change from the −2 to −1 s pre-stimulus baseline, and averaged across trials within each session. Color shows the condition estimate of a linear mixed-effects model, power ~ condition + (1 | participant), fitted at each time-frequency point. Dashed lines mark onset and offset of the 0.5 s stimulation train; within this window the stimulation artifact above ~16 Hz exceeds the color scale. Black outlines mark points exceeding the cluster-forming threshold (two-tailed $P < .05$). Clusters were tested over 0–2 s and 1–120 Hz against a null distribution from 1,000 permutations of condition labels within participants, with cluster mass weighted by time-frequency area. No cluster reached significance (smallest cluster-level $P$: Fz, 0.79; Cz, 0.92; Pz, 0.89). Fz, $n = 21$ Active and 21 Sham sessions; Cz, $n = 18$ and 20; Pz, $n = 21$ and 20.

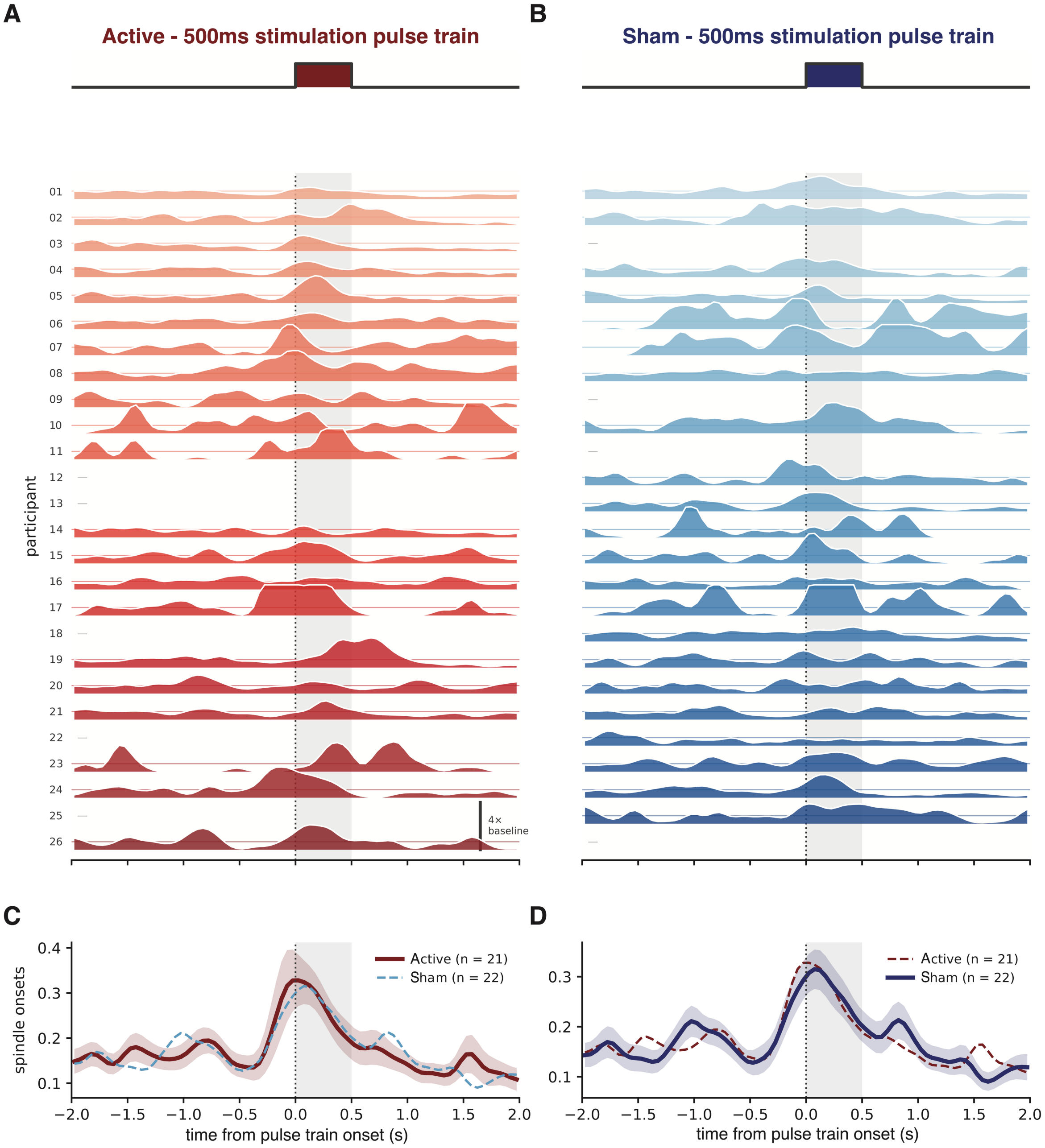



**Figure S2. Spindle onset relative to the stimulation pulse train.**

(A) The stimulation protocol, a 500 ms pulse train starting at 0 s. Red indicates the Active and blue the Sham condition.

(B) Ridgeline plot with one row per participant for Active (red) and Sham (blue) stimulation. Each row shows the spindle onset rate in 50 ms bins from −2 to +2 s around pulse-train onset over the centroparietal cluster (C4, C6, CP2, CP4, CP6, FC4, P2, P4, P6), smoothed with a Gaussian kernel ($\sigma = 75$ ms). Rates are expressed as fold change over that participant's own pre-stimulus baseline (−2 to −1 s). The thin horizontal line in each row marks that baseline (fold change = 1), and the scale bar marks 4× pre-stimulus baseline. Rows are clipped at the 97th percentile of all values. A dash marks a participant who received $\leq 20$ stimulations in that condition and was therefore not included.

(C) Group mean ± SEM of the absolute onset rate (onsets per s per stimulation per channel), normalized by each participant's number of stimulations and channels. The condition of each column is drawn as a solid line with shading, and the other condition is overlaid as a dashed line for comparison (Active n = 21, Sham n = 22). In all panels, the dotted vertical line marks pulse-train onset and the shaded band marks the 500 ms pulse train.

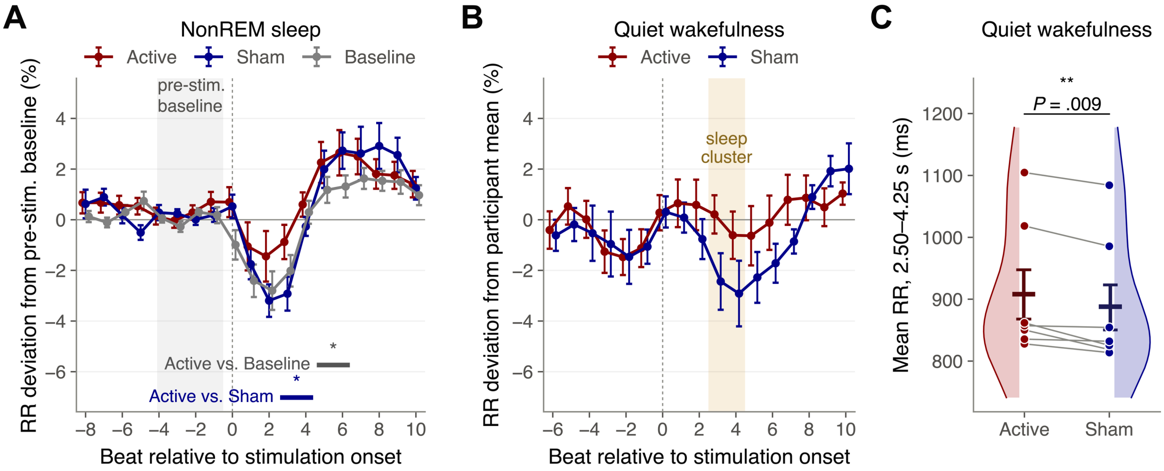


**Figure S3. Beat-indexed cardiac response during NonREM sleep and waking rest, and the waking-rest window test.**

(A) NonREM sleep, beat-indexed: one measured RR interval per beat, plotted against beat number relative to the beat containing pulse-train onset, with the median RR of the beats falling in −4 to 0 s as pre-stimulus baseline (light gray band). Markers are means across recordings, error bars ± SEM, dodged horizontally to separate the conditions (Active, $n = 17$ recordings; Sham, $n = 16$; Baseline, $n = 21$; 25 participants). Horizontal bars mark significant clusters, colored by the condition Active is compared against: Active versus Sham (blue, beats +3 to +4, $P = .017$) and Active versus Baseline (gray, beats +5 to +6, $P = .032$); Sham and Baseline did not differ. Statistics are linear mixed-effects models as in Fig. 6A fitted at each beat with cluster-based permutation over beats (5,000 permutations) restricted to the a-priori window (beats +2 to +8).

(B) Waking rest, beat-indexed, as in A for the waking session of Fig. 6B: 0.5-s, 100-Hz pulse trains delivered in randomized order to the cymba conchae (Active) or the scapha (Sham) while participants ($n = 7$) were awake and resting. RR is shown without pre-stimulus baseline correction, as percentage deviation from each participant’s mean RR across all included pulse trains of both sites. Yellow shading marks beats +3 to +4, the Active versus Sham cluster during NonREM sleep (in A). Panels A and B share the y-axis range.

(C) Waking rest: mean RR interval +2.50 to +4.25 s after pulse-train onset, the extent of the Active versus Sham cluster during NonREM sleep (Fig. 6A); one point per participant and condition, gray lines join a participant’s two conditions; half-violins, kernel density; black bars, mean ± SEM. RR intervals in this window were longer under Active than under Sham stimulation (908 vs 888 ms; +20.3 ms, 2.2 % of mean RR; paired $t_6 = 3.83$, two-sided $P = .009$; exact permutation $P = .016$; 7 of 7 participants; 26–32 pulse trains per participant and site).

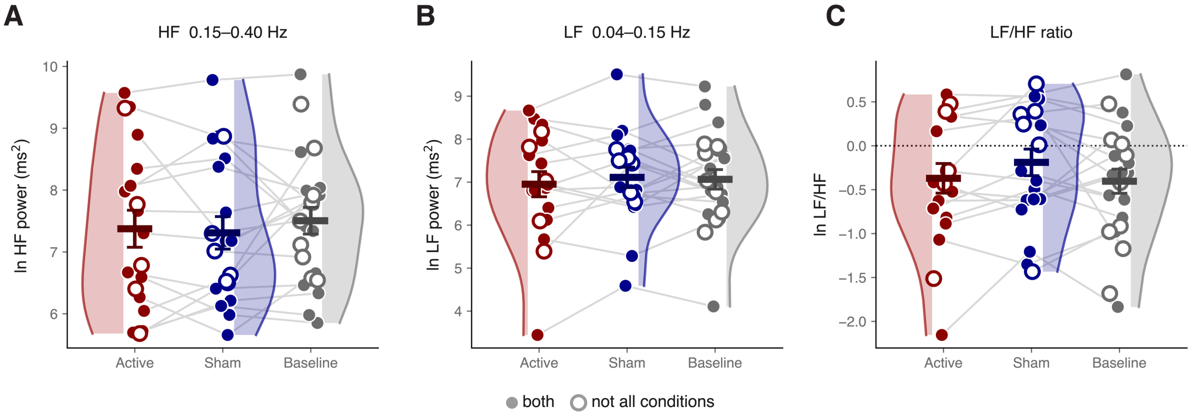



**Figure S4. Frequency-domain heart rate variability during NREM sleep**.
(A-C) Heart rate variability expressed as (A) high-frequency power (HF, 0.15–0.40 Hz), (B) low-frequency power (LF, 0.04–0.15 Hz) and (C) the LF/HF ratio. The dotted line in marks a ratio of one Each point is one recording, i.e. one participant × condition; half violins show the distribution across recordings, gray lines join a participant's naps, filled markers indicate participants contributing all three conditions and open markers those contributing fewer, and the horizontal tick with whiskers is the mean ± SEM across recordings. Active n = 19 recordings, Sham n = 20, Baseline n = 23, over 25 participants. No contrast approached significance in any measure: HF, Active – Sham +0.10 ln $ms^2$, $P = .60$; LF, −0.08 ln $ms^2$, $P = .68$; LF/HF, −0.16 ln units, $P = .16$. Comparisons against the Baseline condition were likewise null (all $P \geq .40$ for HF and LF).

**Table S1**. **Sleep macroarchitecture**

| **Parameter** | **Active**<br>(n = 25) | **Sham**<br>(n = 26) | **Baseline**<br>(n = 26) | **F** | ***P*** | $\boldsymbol{P}_{\textbf{FDR}}$ |
| --- | --- | --- | --- | --- | --- | --- |
| *TST (min)* | 71.2 (21.0) | 79.5 (17.0) | 72.1 (13.8) | 3.63 (2,49.2) | .034 | .068 |
| *WASO (min)* | 7.4 (13.5) | 7.6 (11.4) | 5.4 (5.9) | 0.40 (2,49.7) | .674 | .674 |
| *N1 (min)* | 4.4 (4.2) | 6.5 (5.2) | 5.1 (3.5) | 2.85 (2,49.3) | .068 | .081 |
| *N2 (min)* | 44.8 (16.1) | 51.7 (15.8) | 43.3 (14.7) | 3.23 (2,49.6) | .048 | .072 |
| *N3 (min)* | 12.9 (11.0) | 10.2 (9.5) | 18.1 (13.6) | 3.95 (2,48.8) | .026 | .068 |
| *REM (min)* | 9.1 (9.6) | 11.0 (9.5) | 5.6 (6.7) | 6.04 (2,49.3) | .005 | **.027** |
| *WASO (%)* | 9.4 (14.2) | 9.2 (14.0) | 7.2 (8.0) | 0.38 (2,49.5) | .687 | .700 |
| *N1 (%)* | 5.9 (5.8) | 7.4 (5.3) | 7.2 (5.6) | 0.77 (2,48.7) | .469 | .700 |
| *N2 (%)* | 57.2 (15.8) | 58.9 (14.2) | 55.7 (16.4) | 0.36 (2,49.4) | .700 | .700 |
| *N3 (%)* | 17.1 (14.8) | 12.2 (11.6) | 23.1 (17.1) | 4.28 (2, 48.8) | .019 | **.048** |
| *REM (%)* | 10.4 (10.1) | 12.2 (10.5) | 6.7 (8.0) | 5.00 (2, 49.3) | .011 | **.048** |

Mean (SD); TST = total sleep time, WASO = wake after sleep onset, REM = rapid eye movement; %-values expressed as % of the sleep period (TST + WASO); $P_{FDR}$, Benjamini–Hochberg false-discovery-rate correction applied separately to the six duration measures in minutes and the five percentage measures; Bold *P*-values express significant differences after FDR correction

#### Table S2. Slow oscillation and spindle parameters for stimulated, post-stimulation and unstimulated events

| | Mean (SD) | | | Channels with $q < .05$ (of 58) | | |
|---|---|---|---|---|---|---|
| **Parameter** | **Baseline** | **Sham** | **Active** | **Active − Baseline** | **Sham − Baseline** | **Active − Sham** |
| **Slow oscillations** | | | | | | |
| *Stimulated* | | | | | | |
| Density (per min) | 0.70 (0.29) | 0.44 (0.32) | 0.54 (0.32) | 21 (−) | 46 (−) | 0 |
| Duration (s) | 1.22 (0.06) | 1.22 (0.08) | 1.24 (0.15) | 0 | 0 | 0 |
| Peak-to-trough amplitude (µV) | 156.9 (25.0) | 157.9 (26.4) | 164.9 (30.1) | 0 | 0 | 0 |
| Up-state amplitude (µV) | 58.0 (12.0) | 60.7 (11.5) | 66.5 (17.1) | 38 (+) | 0 | 0 |
| *Post-stimulation* | | | | | | |
| Density (per min) | 1.21 (0.80) | 0.83 (0.76) | 0.99 (0.80) | 0 | 0 | 0 |
| Duration (s) | 1.21 (0.06) | 1.19 (0.08) | 1.22 (0.11) | 0 | 0 | 0 |
| Peak-to-trough amplitude (µV) | 142.6 (27.4) | 140.0 (24.9) | 143.4 (29.6) | 0 | 0 | 0 |
| Up-state amplitude (µV) | 56.6 (13.1) | 55.9 (11.9) | 57.5 (14.4) | 0 | 0 | 0 |
| *Unstimulated* | | | | | | |
| Density (per min) | 0.71 (0.42) | 0.94 (0.33) | 0.89 (0.31) | 23 (+) | 40 (+) | 0 |
| Duration (s) | 1.21 (0.06) | 1.20 (0.07) | 1.24 (0.11) | 3 (+) | 0 | 0 |
| Peak-to-trough amplitude (µV) | 128.0 (26.1) | 134.0 (24.6) | 138.5 (28.0) | 0 | 0 | 0 |
| Up-state amplitude (µV) | 52.3 (12.6) | 50.7 (11.9) | 53.7 (13.4) | 0 | 0 | 0 |
| **Spindles** | | | | | | |
| *Stimulated* | | | | | | |
| Density (per min) | 0.31 (0.16) | 0.21 (0.16) | 0.26 (0.14) | 0 | 22 (−) | 0 |
| Duration (s) | 0.93 (0.11) | 0.91 (0.12) | 0.86 (0.12) | 0 | 0 | 0 |
| Peak-to-trough amplitude (µV) | 20.0 (5.4) | 20.3 (5.2) | 18.1 (4.1) | 16 (−) | 0 | 9 (−) |
| Frequency (Hz) | 13.39 (0.57) | 13.38 (0.51) | 13.43 (0.50) | 0 | 0 | 2 (−) |
| *Post-stimulation* | | | | | | |
| Density (per min) | 2.02 (1.10) | 1.12 (0.86) | 1.38 (0.95) | 58 (−) | 58 (−) | 0 |
| Duration (s) | 0.71 (0.06) | 0.72 (0.08) | 0.70 (0.09) | 0 | 0 | 0 |
| Peak-to-trough amplitude (µV) | 17.4 (4.3) | 17.8 (4.3) | 17.2 (3.5) | 0 | 0 | 0 |
| Frequency (Hz) | 13.32 (0.57) | 13.33 (0.47) | 13.40 (0.49) | 0 | 0 | 0 |
| *Unstimulated* | | | | | | |
| Density (per min) | 6.35 (1.22) | 7.12 (1.26) | 6.79 (1.61) | 0 | 47 (+) | 0 |
| Duration (s) | 0.81 (0.07) | 0.83 (0.07) | 0.81 (0.06) | 0 | 0 | 0 |
| Peak-to-trough amplitude (µV) | 18.5 (4.3) | 19.2 (4.3) | 18.6 (3.5) | 0 | 0 | 0 |
| Frequency (Hz) | 13.40 (0.55) | 13.41 (0.45) | 13.51 (0.49) | 0 | 0 | 0 |

Values are the mean (SD) across participants of each participant’s value averaged over the 58 scalp channels; n = participants (Baseline/Sham/Active).

Event classes: stimulated, stimulation onset falls within the event’s start–end interval; post-stimulation, the event begins within the 5-s inter-stimulus interval without containing a stimulation; unstimulated, all remaining events. In the Baseline nap, “stimulation” refers to the closed-loop SO detections that would have triggered a stimulus (no stimulus delivered).

Density is events per minute of N2 + N3 sleep. For stimulated (and, partly, post-stimulation) events it reflects the stimulation (Baseline: detection) rate and is a manipulation check rather than an outcome.

Post-stimulation density scales with the number of triggers, because an event can only fall in this class if it begins within 5 s after a trigger (stimulation, or detection in Baseline). Triggers per minute of N2 + N3 differed between conditions (Baseline 2.75, Sham 1.60, Active 2.15). Expressed per trigger, the post-stimulation spindle rate was equivalent across conditions (Baseline 0.76, Sham 0.76, Active 0.75 spindles per trigger), so the lower post-stimulation spindle density in Sham and Active reflects fewer triggers rather than a change in spindle generation; Active and Sham did not differ at any channel.

Contrast columns give the number of channels (of 58) at which the contrast was significant after Benjamini–Hochberg correction across channels ($q < .05$), from the per-channel linear mixed model value ~ condition + (1 | participant) fitted by REML; the sign in parentheses is that of the median estimate over the significant channels (+, higher in the first-named condition).

SO, slow oscillation; SD, standard deviation.
